# Generative modeling of microscopy reveals sequence determinants of protein localization

**DOI:** 10.64898/2026.12.28.777043

**Authors:** Sandeep Kambhampati, Diangen Lin, Kevin K. Yang, Eric Zimmermann, Shantanu Singh, Alex X. Lu, Fei Chen

**Author notes:** Jointly supervised this work (Alex X. Lu, Fei Chen).

## Abstract

Protein sequence encodes information that directs proteins to intracellular compartments, yet the sequence features responsible for protein localization remain unknown for many human proteins. Large-scale fluorescence microscopy datasets pair protein sequences with images of their subcellular localization patterns, providing a way to learn how sequence shapes localization. Here, we show that Vermeer, an autoregressive generative image model, learns sequence determinants of protein localization by generating fluorescence images conditioned on protein sequence and landmark stains of cellular morphology. Vermeer recovers rich spatial features of protein localization, such as single-cell variability in protein localization associated with cell-cycle phase. We interpret Vermeer’s learned weights and internal representations and find that Vermeer sharply identifies a diverse range of localization signals, including rare, non-canonical mechanisms of protein localization. Furthermore, Vermeer does so without any supervision from human annotations of compartment labels or targeting signals. Remarkably, although trained on wild-type protein sequences, Vermeer recapitulates experimentally observed changes in localization induced by sequence deletions. By combining attention analysis with systematic *in silico* mutagenesis, we identify candidate localization sequences in 322 human proteins lacking annotated targeting signals. Furthermore, fine-tuning Vermeer on an optical pooled screen of intrinsically disordered regions reveals how sequence composition and patterning influence nuclear condensate formation. Together, these findings demonstrate that generative models of cellular phenotypes can learn underlying molecular mechanisms and enable virtual perturbation experiments to discover how protein sequence shapes cellular organization.

## Introduction

Eukaryotic cells spatially organize biochemical processes by localizing proteins to distinct intracellular compartments^1^. Cells regulate protein localization, in part, by encoding information in the protein’s sequence. Localization signals and biophysical properties of the resulting protein, for example, affect where the protein can potentially localize within a given cellular context^2,3^. Missense mutations to a protein’s sequence can result in mislocalization associated with numerous diseases, highlighting the importance of understanding how protein sequence governs protein localization^4^.

Although decades of research have identified a diverse array of protein localization signals, our understanding of how protein sequence governs localization remains incomplete^1,5^. Even within an organelle, proteins can achieve similar localization patterns through distinct molecular mechanisms^6,7^. Furthermore, the activity of individual localization signals can depend on the broader sequence and cellular context in which they reside^1,8^. Experimentally identifying these sequence determinants through systematic mutagenesis remains challenging to scale across the proteome. Computational approaches have largely focused on predicting the compartments to which proteins localize or identifying specific classes of targeting signals^9–11^. However, a more general framework that can predict how changes in protein sequence alter spatial localization patterns and identify the sequence features underlying these changes would enable a systematic investigation of the sequence rules governing protein localization.

Fluorescence microscopy provides a rich representation of protein localization along with cellular context^12,13^. Microscopy images capture cellular context in the form of a cell’s morphology. Imaging also offers a natural way to measure single-cell variability in protein localization and capture multi-localizing patterns, including *relative* intensities of distribution across multiple compartments^14^. Images capture fine-grained patterns, such as sub-compartmental gradients or textural cues, that are lost when reduced to discrete localization labels. For this reason, large datasets have systematically imaged protein localization, for example, collecting images for 13,080 proteins across 40 cell-lines in the Human Protein Atlas (HPA)^12^. More recently, optical pooled screening has enabled the collection of microscopy images across large libraries of protein sequence variants^8,15^. These datasets provide an opportunity to learn the relationship between protein sequence and localization directly from images.

Recently, we developed Vermeer, a channel-adaptive autoregressive model that generates fluorescence microscopy images of protein localization conditioned on amino acid sequence and cellular morphology^16^. While we demonstrated that Vermeer could accurately predict localization patterns for unseen proteins, it remained unclear whether generative training on microscopy images enabled the model to learn the underlying sequence rules governing protein localization.

Here, we investigate whether generative models of protein localization can be used to predict the consequences of sequence variation and identify the sequence determinants of protein localization. Building upon the Vermeer framework, we improve model training and extend its benchmarking to establish its ability to capture fine-grained biological features of protein localization. For example, Vermeer reproduces cell-to-cell variability in localization associated with cell-cycle phase and captures relative distribution across compartments for multi-localizing proteins. By generating images for many proteins from the same landmark stains, Vermeer also enables *in silico* multiplexing beyond the number of channels that can be acquired in a single experiment.

We further demonstrate that Vermeer learns attention scores over sequences which can be interpreted to identify localization signals. Notably, beyond highlighting known localization signals, *in silico* deletions of these signals perturb the model’s prediction of localization, even though such perturbations are not represented during training. Vermeer recapitulates a wide variety of mechanisms of protein localization, including rare and non-canonical mechanisms, and through interpretable attention scores and *in silico* sequence perturbations, enables discovery of potentially novel mechanisms of protein localization. Vermeer thus exemplifies how generative models of cellular phenotypes can enable virtual experiments that produce testable hypotheses about sequence-phenotype relationships. With Vermeer, we demonstrate that generative pretraining on data alone, without supervision from localization labels or annotations of localization signals, identifies protein sequence features that determine protein localization.

## Results

### Vermeer generates high-quality images of protein localization

Vermeer is designed to generate fluorescence microscopy images depicting protein subcellular localization, conditioned on the protein’s amino acid sequence and “landmark stains” depicting cell morphology, a task we refer to as “virtual staining”. Here, we further optimized model training and expanded our evaluation of Vermeer’s ability to capture biologically relevant features of protein localization. We trained Vermeer on the Human Protein Atlas (HPA)^12^, which includes the landmark stains for the nucleus (DAPI), microtubule (anti-tubulin), and endoplasmic reticulum (anti-CALR) in addition to staining a protein of interest.

One important feature of Vermeer is its ability to accommodate microscopy datasets with different combinations of image channels and landmark stains through its channel-adaptive design. We do this by independently tokenizing each channel and adopting an autoregressive architecture over this multi-channel token sequence (**Figure 1A)**. We introduce delimiter tokens to indicate the boundaries of each channel to the model. Because delimiter tokens are specific to each channel, this also enables flexible ordering of channels. The model is trained on a next-token prediction task across all channels, to encourage learning cross-channel dependencies. This enables Vermeer to generalize to large-scale datasets that collect different sets of landmarks than the HPA, which we later exploit to generate images for datasets with only nuclear markers.

**Figure 1.**
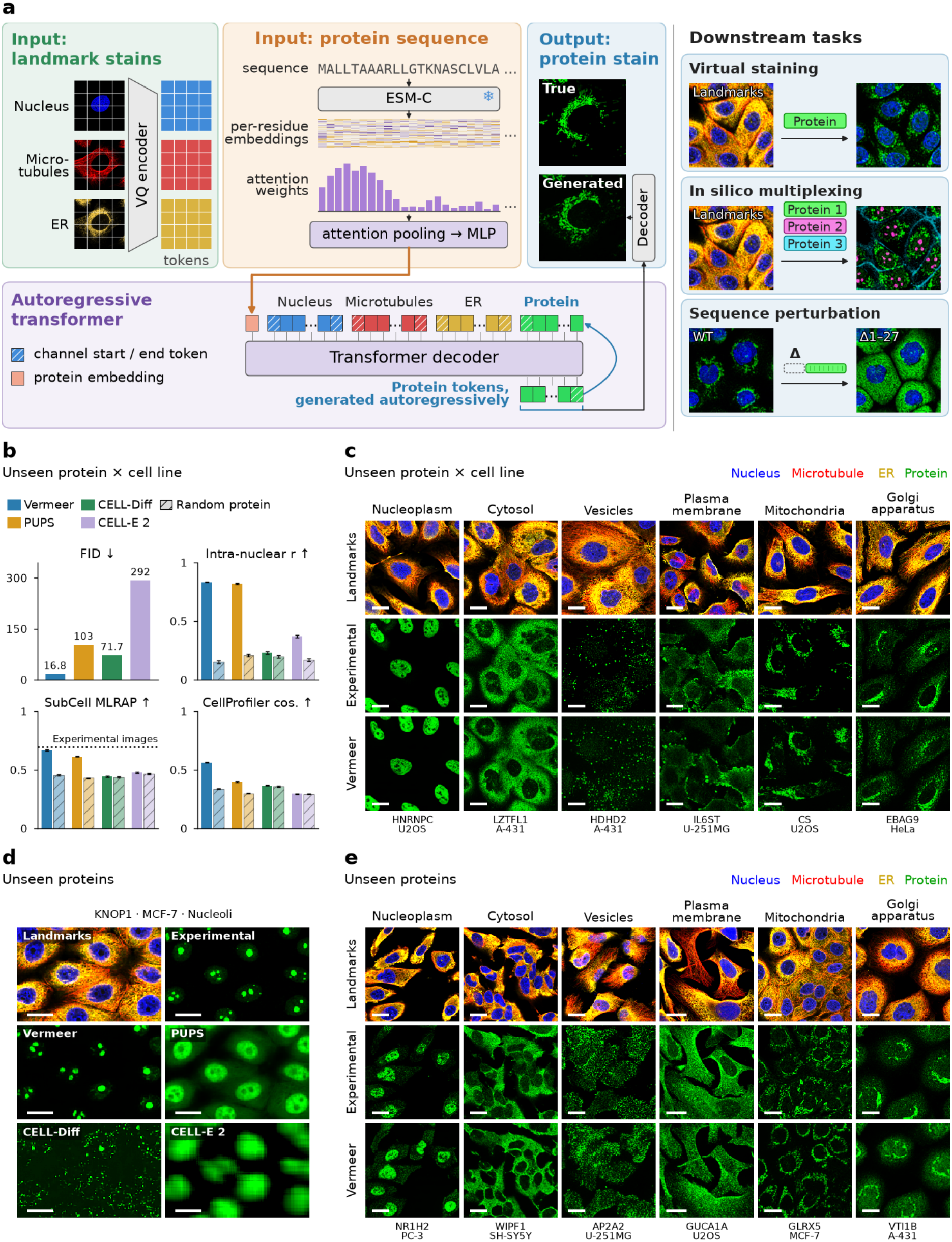
Vermeer accurately predicts spatial patterns of protein localization from protein sequence and cellular morphology. **a)** Overview of Vermeer architecture. Vermeer conditions generations based on protein language model (ESM-C 600M) representations of protein sequence. Individual channels of fluorescent microscopy images are tokenized into discrete codes and concatenated to form a multi-channel sequence. An autoregressive transformer is trained on a next-token prediction task to generate each channel of this token sequence. At inference, the landmark channels and protein embedding are provided, and the protein channel’s tokens are generated and decoded into an image. Vermeer supports diverse downstream tasks, including virtual staining (predicting a protein’s spatial distribution from its sequence and cellular landmark stains), *in silico* multiplexing (generating stains for multiple proteins within the same cellular context), and predicting the effects of sequence perturbations (generating stains for modified protein sequences to assess how sequence changes affect localization). **b)** Comparison of Vermeer with PUPS, CELL-Diff and CELL-E 2 on unseen-protein-x-cell-line split (n = 7,323 fields-of-view). All baseline models are retrained with the same preprocessing and data splits as Vermeer. Random protein baseline (generation using a random protein embedding) is shown as a hatched bar. Models are compared across multiple metrics: Fréchet Inception Distance (FID), Pearson correlation of intra-nuclear proportion (intra-nuclear r), ability of an image classifier, SubCell, to predict protein localization labels from generated images (multi-label ranking average precision, MLRAP), cosine similarity of CellProfiler features between experimental and generated images (CellProfiler cos). See **Methods** for more details on metrics. All error bars are ±1 standard error of mean (s.e.m.) over images, except for intra-nuclear r which indicates a bootstrap s.e. (1,000 resamples). **c)** Representative experimental and Vermeer-generated protein stains across the six most prevalent localization classes in the unseen-protein-x-cell-line split (protein and cell-line denoted at bottom of each column), alongside the corresponding landmark stains. Top to bottom: experimental landmark stains, experimental protein stains, Vermeer-generated protein stains. **d)** Representative experimental (top right) and generated protein stains from Vermeer (Middle left), PUPS (Middle right), CELL-Diff (Bottom left) and CELL-E2 (Bottom right) for a protein from the unseen protein split, alongside the corresponding landmark stain. Top left: experimental landmark stain. **e)** Representative experimental and Vermeer-generated protein stains across the six most prevalent localization classes in the unseen-protein split (protein and cell-line denoted at bottom of each column), alongside the corresponding landmark stains. Top to bottom: experimental landmark stains, experimental protein stains, Vermeer-generated protein stains. Scale bars: 20 µm (c–e)

To condition image generation on protein sequence, we leverage ESM-C 600M which is pretrained on a masked language modeling task using a large, diverse corpus of protein sequences across species^17^. This pretraining task produces embeddings that capture important features of protein structure and function, including localization^9,17–19^. To accommodate proteins of variable length, each protein is passed through an attention-pooling layer followed by an MLP projector which projects the ESM embedding into Vermeer’s dimensionality. This “prefix” embedding is concatenated to the start of the token sequence to condition generations. This attention mechanism also provides a means of interrogating how Vermeer weights individual residues when constructing a representation of protein sequence for localization prediction.

To evaluate Vermeer’s ability to generalize to new cellular contexts and protein sequences, we considered three settings: (i) unseen protein-x-cell-line split, where specific combinations of proteins and cell-lines are held out during training, (ii) unseen cell-lines (HepG2, GAMG and SK-MEL-30), which are never seen during training, and (iii) unseen proteins, which are never seen during training (removing proteins with ≥90% sequence identity to any training protein, **Methods**). To systematically compare Vermeer with existing models of protein image generation, we retrained PUPS^20^, CELL-Diff^21^, and CELL-E 2^22^ using the same data splits and preprocessing as Vermeer. To assess both image quality and biological fidelity, we computed several evaluation metrics. These include the Frechet Inception Distance^23^ (FID) to assess the similarity of generated and experimental image distributions; the Pearson Correlation Coefficient (PCC) of intra-nuclear proportion between true and generated images; the ability to generate the correct localization pattern as determined by a pretrained image classifier, SubCell^24^, and evaluated by the multi-label ranking average precision metric (MLRAP); and the cosine similarity of CellProfiler^25^ features computed from the true and generated images **(Methods)**. For each model, we additionally evaluated a baseline based on generating the true stain with a random protein’s embedding. This baseline tests whether the model uses protein-specific conditioning to predict localization, rather than simply reproducing the overall image distribution. Even without relying on sequence conditioning, the random-protein baseline achieves non-trivial performance due to the skewed class distribution of the HPA (71% of proteins localize to the nucleus or cytoplasm).

Vermeer outperformed all state-of-the-art (SOTA) models on all of these metrics on the unseen-protein-x-cell-line split (**Figure 1B, Supplementary Figure 1A).** Generated images capture diverse localization patterns, including for nuclear, cytosolic, vesicular, plasma-membrane, mitochondrial, and Golgi localizing proteins **(Figure 1C).** Qualitatively, Vermeer produced higher quality generations with greater spatial detail and perceptual realism than the SOTA methods (**Supplementary Figure 2A).** For example, although PUPS captures broad spatial distributions, its generations are overly smoothed. As a result, compartments with similar overall distributions—such as the plasma membrane versus the cytosol, or the Golgi apparatus versus mitochondria—appear visually similar in PUPS outputs, whereas experimental stains and Vermeer generations distinguish them through sharper textural features (**Supplementary Figure 2A**). Thus, beyond predicting coarse intracellular distributions, Vermeer captures fine-grained features of subcellular organization.

Vermeer additionally generated biologically faithful localization patterns for unseen proteins and unseen cell-lines. In these contexts, Vermeer outperformed all SOTA models across all evaluated metrics except for similar performance to PUPS on PCC of intra-nuclear proportion (**Supplementary Figure 1B-C**). Qualitatively, Vermeer produced sharper, more biologically faithful localization patterns for unseen proteins than competing methods (**Figure 1D, Supplementary Figure 2B**). Vermeer captured diverse localization classes for unseen proteins, indicating that it successfully leverages latent localization information in the ESM embeddings (**Figure 1E**). Although performance for unseen proteins was lower than for unseen-protein-x-cell-line combinations, the ability to generalize to unseen proteins indicates that Vermeer has learned biologically meaningful relationships between protein sequence and spatial localization patterns that extend beyond the proteins profiled during training.

To extend virtual staining to finer spatial scales, we trained a variant of Vermeer, Vermeer-multi-scale. Vermeer-multi-scale was jointly trained on multiple imaging resolutions, including full fields-of-view, subfield crops and single-cell crops and conditioned on mean-pooled ESM-C 6B embeddings (**Methods**). This variant achieved performance comparable to Vermeer on full fields of view (**Supplementary Figure 1A**) while also generating protein stains from higher-resolution landmark images of subfields and single-cell crops (**Supplementary Figure 3**). For consistency, we use Vermeer (trained on attention-pooled ESM-C 600M embeddings at a single resolution, full field-of-view) throughout the rest of the manuscript.

To assess how the scale and diversity of the training data contribute to Vermeer’s performance, we performed a series of data downsampling experiments. We trained Vermeer across two axes of scaling. We first trained Vermeer on nested subsets of the data containing 10%, 25%, and 50% of the training proteins, representing all 37 training cell-lines from the HPA. Separately, we trained Vermeer on the most prevalent cell-line (U2OS) in the data, the three most prevalent cell-lines, and the ten most prevalent cell-lines, including all proteins imaged in each cell-line. Across both axes of scaling, increasing the number of training proteins or training cell-lines improved performance for multiple evaluation metrics on all validation data splits (**Supplementary Figure 4A-B).** To separate the contribution of data diversity from data scale, we trained two variants of Vermeer using half the images in the full pretraining dataset. One variant used two fields-of-view from half of the protein-x-cell-line pairs, while the second variant used one field-of-view from all protein-x-cell-line pairs. At the same training dataset size, retaining all protein-x-cell-line pairs improved model performance and recovered most of the full model’s performance despite being trained on half of the data (measured relative to the full model’s random baseline, the model trained on all antibody-cell-line pairs achieved 99% of the full model’s improvement in intra-nuclear Pearson r, **Supplementary Figure 4C).** These results suggest that sampling diverse proteins and cellular contexts improves the performance of generative models of protein localization beyond increasing image count alone.

### Vermeer learns spatial features of protein localization

Having established that Vermeer accurately predicts subcellular localization patterns, we next asked whether the model captures biological features of protein localization beyond compartment identity. Protein localization is a context-dependent and quantitative phenotype: a protein may vary in its localization across individual cells, distribute across multiple compartments, and exhibit distinct spatial relationships with other proteins^12,26^. These features are not readily captured by discrete localization labels but are directly encoded in microscopy images^14^. We therefore investigated the extent to which Vermeer learns each of these dimensions of protein localization.

### Vermeer predicts single-cell variability of protein localization

First, we sought to investigate predictions of variability of protein localization across individual cells. Protein localization can vary substantially across individual cells, even within the same cell type context, reflecting differences in cellular state. For example, many proteins relocalize between the nucleus and the cytosol in a cell-state dependent manner^27^. To assess whether Vermeer captures this single-cell variability, we quantified the intra-nuclear proportion (INP) of protein intensity across individual cells for a given protein. We then computed the standard deviation (SD) of the intra-nuclear proportion across cells, providing an easily quantifiable and biologically grounded metric of single-cell variability. The true standard deviation of intra-nuclear proportion of protein intensity in the unseen-protein-x-cell-line split is correlated with that of Vermeer generations (r = 0.77, **Figure 2A).** This correlation exceeds a baseline based on copying the variability of the same proteins in the training split (r = 0.17, **Supplementary Figure 5A)**, suggesting that Vermeer learns how cell-line contextually impacts localization variability.

**Figure 2.**
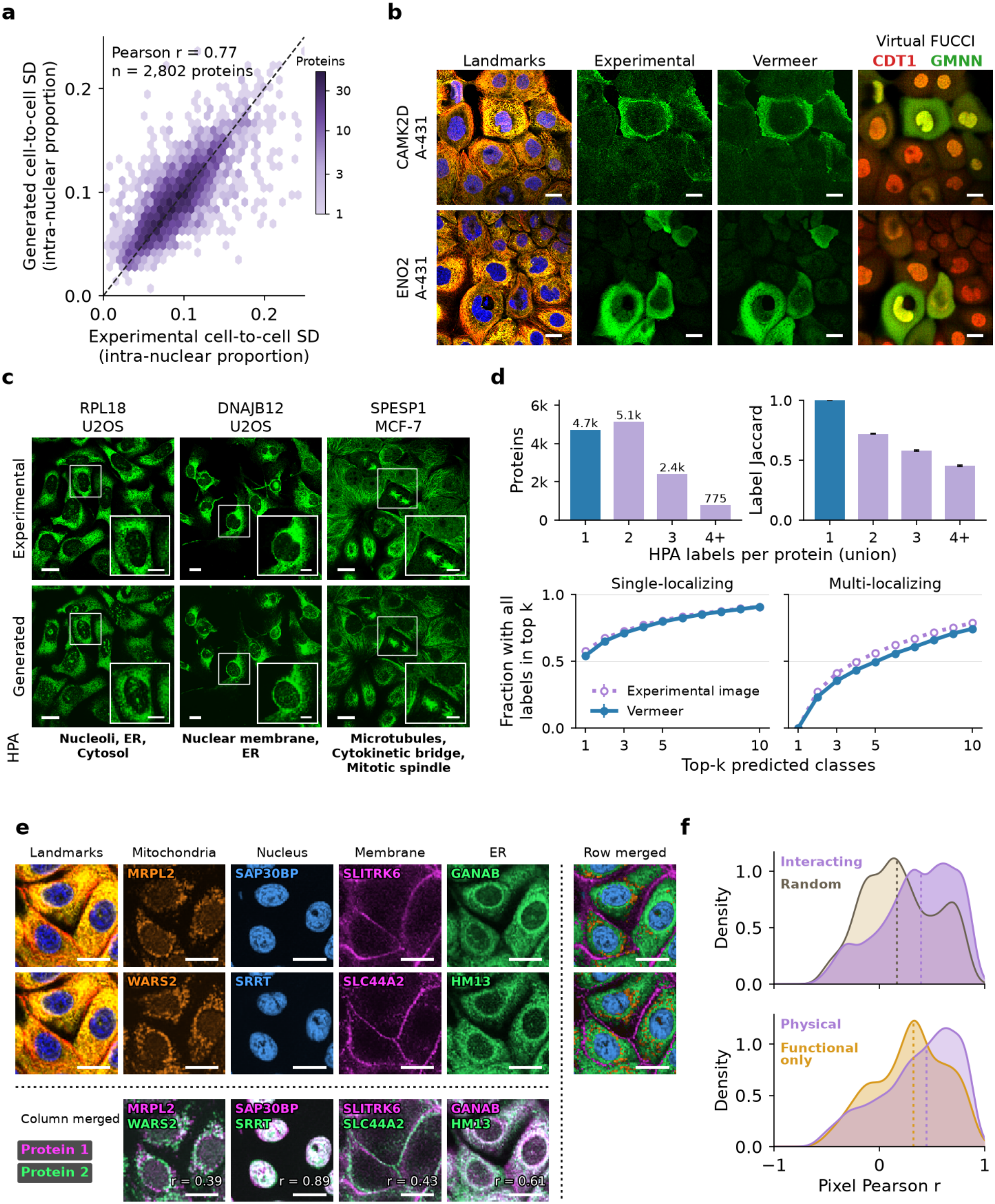
Vermeer captures quantitative and context-dependent features of protein localization. **a)** Cell-to-cell variability in the unseen-protein-x-cell-line split, quantified as the standard deviation of the per-cell intra-nuclear proportion (the fraction of total protein stain intensity within the nucleus versus the cytoplasm, **Methods**) across cells. Each point represents one protein, for which the standard deviation is calculated across cells within each cell line and summarized by the median across cell-lines. Dashed line, y=x. **b)** Representative fields of view illustrating cell-to-cell variation in the localization and relative fluorescence intensity of CAMK2D and ENO2. From left to right: experimental landmark stains, experimental protein stains, Vermeer-generated protein stains, and an overlay of virtually stained CDT1 (red) and GMNN (green), two cell cycle markers used in the FUCCI-reporting system. **c)** Representative fields-of-view of multi-localizing proteins for experimental protein stains (top) and corresponding Vermeer-generated protein stains (bottom). Human Protein Atlas localization labels for the experimental stain are shown below each column. **d)** Top left: distribution of all proteins in the HPA dataset grouped by the number of distinct localization labels, pooled across all available fields-of-view for each protein (n = 13,013 proteins; 4,710 with one label across all fields-of-view, 5,129 with two, 2,399 with three and 775 with four or more.) Top right: consistency of HPA localization annotations, grouped by number of distinct localization labels per protein, and quantified for each protein as the mean pairwise Jaccard similarity between label sets (**Methods**) across antibody–cell-line combinations (n = 11,994 proteins with at least two combinations). Error bars indicate ±1 standard error of mean (s.e.m.) across proteins. Bottom: fraction of images in the unseen-protein-x-cell-line split for which all annotated HPA localization labels are included in the SubCell classifier’s top-*k* predictions, shown separately for images annotated with a single localization label (left, n = 4,256 images, 1,763 proteins) and images annotated with multiple localization labels (right, n=3,246 images, 1,380 proteins). Solid line: SubCell classification from Vermeer generated stain, dotted line: SubCell classification from experimental stain. **e)** In-silico multiplexing of eight proteins conditioned on the same field-of-view (MCF-7 cell-line) First column: experimental landmark stains, next four columns: generated protein stains for two proteins associated with the same organelle. Third row: Overlay of the two protein stains within each column, with pixel-wise Pearson correlation labeled. Sixth column: Overlay of the four protein stains within each row. **f)** Co-localization of virtually stained proteins for all 1,501 proteins imaged in the MCF-7 cell-line in the HPA, generated onto the same 8 reference fields-of-view. Co-localization quantified by pixel-wise Pearson correlation between pairs of generated protein stains within cell masks, averaged across the 8 fields-of-view (**Methods)**. Top: kernel density estimate of correlations for high-confidence STRING interacting pairs (STRING combined score > 850, n = 2,256) and randomly selected pairs with no STRING link (n = 2,256). Median r = 0.39 (interacting) vs. 0.17 (random). Bottom: kernel density estimate of correlations for STRING physical-interaction pairs (physical-subnetwork score > 700, n = 1,779) versus functional-only (combined score > 700 and absent from physical network, n=693). Median r = 0.45 (physical) vs 0.32 (functional-only). Dashed line indicates median. Scale bars: 20 µm (b, c, e); 10 µm (c, insets)

We further analyzed specific examples of genes that demonstrate single-cell variability. Genes with single-cell variability can vary in their localization across cells, as well as their relative intensity across cells. To quantify intensity variability, for each gene, we measured the mean protein intensity within each segmented cell and computed the coefficient of variation (CV, defined as standard deviation divided by the mean across cells, **Methods**) across all cells in the unseen-protein-x-cell-line split (median gene CV = 0.26). For genes with high intensity variability, such as CAMK2D and ENO2 (CAMK2D CV = 0.40, 90th percentile; ENO2 CV = 1.07, 99.9th percentile), Vermeer accurately predicted, per cell, both the single-cell protein intensity and the localization pattern (**Figure 2B**). We further found that CAMK2D and ENO2 are implicated in cell-cycle related processes in previous literature^28,29^. We therefore hypothesized that Vermeer may learn the relationship between morphological correlates of cell-cycle and protein localization. To test this hypothesis, we virtually stained two cell-cycle proteins, CDT1 and GMNN, which appear in Vermeer’s training data in the HPA. These markers are used in the FUCCI reporter system to visualize and track eukaryotic cell-cycle progression^26,30^. In this system, G1 cells appear red and orange, G1/S cells appear yellow or orange, and S/G2/M cells appear green. The predicted localization and relative intensity of these virtually stained cell-cycle markers are visually correlated with the experimental and generated stains for CAMK2D and ENO2, suggesting that Vermeer indeed learns the morphological correlates of cell cycle (**Figure 2B)**.

We next extended this analysis to all proteins annotated as cell-cycle dependent in the Human Protein Atlas. For these proteins, the intra-nuclear proportion of Vermeer generated stains is correlated with the intra-nuclear proportion of experimental stains (r = 0.90) and the variability in intra-nuclear proportion is also correlated between generated and experimental stains (r = 0.88) (**Supplementary Figure 5B-C).** Virtual staining of additional cell-cycle dependent proteins from the same landmark stains reveals distinct patterns of single-cell variability across proteins, but many visually correlate with cell cycle variability as indicated by both the FUCCI markers and the previously analyzed proteins CAMK2D and ENO2 (**Supplementary Figure 5D).** Together, these results suggest that Vermeer leverages morphological features of individual cells to predict cell-state-dependent variation in protein localization. By virtually staining multiple cell-cycle associated markers in the same cellular context, Vermeer enables comparison of their predicted localization, providing a basis for generating hypotheses about how protein localization varies across the cell-cycle.

### Vermeer predicts multi-localization of proteins

Many proteins distribute across multiple subcellular compartments, reflecting their participation in distinct cellular processes^1^. This multi-localization can reflect biological function. For example, RPL18, which encodes a ribosomal subunit, is localized to the nucleolus, the site of ribosome synthesis, as well as to the ER and cytosol, the sites of protein translation **(Figure 2C)**. 64% of proteins (8,303 of 13,013) in the Human Protein Atlas are multi-localizing, when considering the union of annotated labels across all images of that protein, including all cell-lines (**Figure 2D).** To evaluate how concordant the annotations of multi-localizing proteins are across cell-lines and antibodies in the HPA, we computed the “Label Jaccard” metric (mean pairwise Jaccard similarity of label sets across cell-line/antibody combinations; **Methods**). Across multi-localizing proteins profiled in at least two cell-line/antibody combinations, the mean Label Jaccard was 0.653 (only 18% receive identical labels across every combination, 17% have at least two combinations with no labels in common, and the remaining 65% show partial overlap across combinations, **Figure 2D**). To assess whether Vermeer captured single- and multi-localization patterns in the unseen-protein-x-cell-line split, we used SubCell, a pretrained foundation model that can predict protein localization from images, to classify image localization classes from the experimental stain and the generated stain. We compared this classifier’s predictions to the ground-truth human annotations for each image, for both experimental and generated stains. We calculated the fraction of images whose labelled classes all appear in the top-k predictions from the image classifier. For single-localizing proteins, SubCell predicted the labelled class from Vermeer’s generated images almost as often as from the experimental stains (top-1: 0.54 generated vs 0.57 experimental; top-3: 0.71 generated vs 0.72 experimental; **Figure 2D**). Similarly, for multi-localizing proteins, Vermeer recovered most of the classifier’s performance on experimental stains (all labels within the top 5: 0.50 generated vs 0.56 experimental; top 10: 0.75 generated vs 0.79 experimental; **Figure 2C-D)**.

Beyond identifying the compartments a protein localizes to, we next asked whether Vermeer captures the relative distribution of protein signal across these compartments. To address this, we performed an *in silico* deconvolution experiment for proteins annotated with dual localization in the unseen-protein-x-cell-line split. For each compartment, we selected three proteins annotated as single-localizing in the HPA as “marker proteins” of a given compartment and generated their protein stains using the same landmark stains as the protein stain of interest (**Supplementary Figure 6A)**. We smoothed and averaged the marker stains for each compartment to create compartment-specific reference patterns that account for the morphology of individual cells. We then fitted both experimental and generated images of the protein of interest as weighted combinations of these reference patterns (**Methods**). We compared the relative contributions of the two annotated compartments across examples from multiple compartment pairs. For five representative proteins with dual localization, the estimated relative contributions of each compartment were consistent between experimental and generated images (STRADA: experimental nucleoplasm/cytosol 0.214 ± 0.003 / 0.786 ± 0.003 vs generated 0.187 ± 0.003 / 0.813 ± 0.003, **Supplementary Figure 6B**; SMAD6: experimental nucleoplasm/cytosol 0.742 ± 0.014 / 0.258 ± 0.014 vs generated 0.717 ± 0.011 / 0.283 ± 0.011, **Supplementary Figure 6C**; FXN: experimental mitochondria/cytosol 0.357 ± 0.018 / 0.643 ± 0.018 vs generated 0.301 ± 0.015 / 0.699 ± 0.015, **Supplementary Figure 6D**; SLC24A3: experimental Golgi apparatus/cytosol 0.702 ± 0.010 / 0.298 ± 0.010 vs generated 0.709 ± 0.012 / 0.291 ± 0.012, **Supplementary Figure 6E**; TSPAN5: experimental nucleoplasm/plasma membrane 0.386 ± 0.016 / 0.614 ± 0.016 vs generated 0.325 ± 0.015 / 0.675 ± 0.015, **Supplementary Figure 6F**; s.e.m. over 5 independent generation seeds of the marker stains). These results suggest that Vermeer’s generations capture relative differences in a protein’s distribution of localization across multiple compartments, beyond what discrete categorical labels describe.

### Vermeer captures protein co-localization

Finally, we tested whether Vermeer captures spatial relationships between proteins. Experimentally measuring the co-localization of proteins at the proteome scale remains challenging. We therefore asked whether Vermeer enables predictions of protein co-localization by generating and testing localization patterns for thousands of proteins within the same cellular context via *in silico* multiplexed virtual staining. To test this capability, for each of the five most frequently profiled cell-lines in the HPA, we generated virtual stains for all proteins experimentally imaged in that line (11,831 proteins in U2OS, 6,419 in A-431, 6,080 in U-251MG, 1,501 in MCF-7, and 1,189 in HEK293). We generated all proteins conditioned on common landmark stains in the same cells, which enables assessing the degree of co-localization by computing the pixel-wise Pearson correlation between pairs of virtually stained proteins. Proteins which are annotated as localizing to the same compartment exhibit higher pixel-wise correlation than proteins annotated to different compartments (same compartment mean r = 0.54, different compartment mean r = -0.08, **Figure 2E).**

We next asked whether the spatial relationships between proteins captured by Vermeer reflect their functional associations. We compared proteins that are predicted to be interacting in StringDB database^31^ (StringDB score > 850) with random pairs. We further tested whether physically interacting proteins are closer in pixel space than functionally associated proteins, using StringDB annotations of interaction type (physically-interacting proteins defined as StringDB physical-subnetwork score > 700; functionally-interacting proteins defined as StringDB combined score > 700 and absent from physical network). Across the five tested cell-lines, MCF-7 showed the largest difference in median pixel correlation between interacting and random pairs (Δr = 0.22) and between physical and functional-only partners (Δr = 0.13, **Figure 2F**). Both gaps were significant in all five cell-lines (one-sided protein-label permutation test, 10,000 permutations; interacting vs random p < 1e-4 in every cell-line; physical vs functional-only p < 1e-4 in U2OS, A-431 and U-251MG, p = 0.001 in MCF-7 and p = 0.008 in HEK293, **Supplementary Figure 7).** By generating localization stains for thousands of proteins within the same morphological context, *in silico* multiplexing enables systematic investigation of fine-grained co-localization patterns and functional associations.

### Vermeer predicts localization changes across protein isoforms

Having shown that Vermeer captures diverse spatial patterns of protein localization, we next asked whether it could predict how these patterns change due to variation in protein sequence. Although Vermeer was pretrained on microscopy images of thousands of proteins, it was not explicitly trained on the consequences of sequence perturbations. We hypothesized that learning the relationship between protein sequence and localization across the proteome could enable Vermeer to generalize to effects of sequence variation. To do so, we investigated whether Vermeer could predict differences in localization between protein isoforms with no additional fine-tuning.

Alternative translation initiation can generate isoforms with distinct localization through the gain or loss of N-terminal targeting sequences. We leveraged a published microscopy dataset (Ly et al.)^32^ in which alternative translation start sites were identified from ribosome profiling data and tested for isoform-specific localization (**Supplementary Figure 8A).** Each isoform is profiled in one field-of-view and imaged with DAPI and a C-terminal GFP-tagged protein channel. We used the 30 proteins for which both the reference isoform and an N-terminally truncated (n = 16) or extended (n = 14) isoform were imaged. Of these 30 proteins, 13 proteins display differential localization across isoforms, with at least one isoform localized to the mitochondria, while 6 show other localization changes, and 11 are annotated as having no differential localization.

The dataset from Ly et al. differs from the HPA pretraining dataset in several respects, including imaging resolution, protein labeling strategy, and the available landmark stains. The HPA uses immunofluorescence alongside three landmark stains, while this dataset profiles C-terminal GFP tagged proteins with only one nuclear landmark (stained with Hoechst instead of DAPI, as in the HPA). Thus, models that assume a fixed channel architecture for virtual staining could not be applied to this data. Furthermore, the authors’ annotation of “canonical” isoform sequence occasionally differs from the canonical sequence defined in UniProt^33^, a curated resource of protein sequences and functional annotations (4 of 30 genes). UniProt was used to define protein sequences for pre-training and thus, differences in the “canonical” isoform sequence also contribute to discrepancies between true and generated stains.

Despite these differences, Vermeer’s autoregressive architecture allowed us to first generate synthetic microtubule and ER landmark stains from the experimental nuclear stain, and then generate the protein stain conditioned on the nuclear stain and these synthetic landmarks. The resulting generations broadly agreed with the experimental data, which we assessed with multiple metrics of fidelity. First, the intra-nuclear proportion of the protein intensity in the generated stains correlated with the true protein stains (**Supplementary Figure 8B,** r = 0.59, p = 5.6e-7). To test whether these predictions reflect isoform- and gene-specific sequence conditioning, we compared images generated with each field’s matched (“own”) isoform sequence against two sequence-swapping controls conditioned on the same nuclear stain: an isoform-swapped control, which supplies the alternative isoform of the same gene, and a gene-swapped control, which supplies a randomly assigned sequence from a different gene. Generations conditioned on the matched isoform achieved significantly higher correlation of intra-nuclear proportion with the experimental stains than both the isoform-swapped control (true isoform r = 0.59 > other isoform r = 0.53; one-sided Wilcoxon-rank-sum test p= 3.8e-8; statistic obtained by generating multiple seeds, **Methods)** and the gene-swapped control (true gene r = 0.59 > random gene r = -0.01; one-sided Wilcoxon-rank-sum test p=3.1e-14) (**Supplementary Figure 9A**). Second, when evaluated using cosine similarity of CellProfiler features, matched-isoform generations were significantly closer to the experimental stain than isoform-swapped controls and gene-swapped controls (true isoform cos = 0.30 > other isoform cos = 0.24, one-sided Wilcoxon rank-sum test p = 2.8e-7; true gene cos = 0.30 > random gene cos = 0.19, p = 6.2e-14; statistic obtained by generating multiple seeds, **Supplementary Figure 9B, Methods).**

We next assessed whether Vermeer further learns isoform-specific differences in localization. The difference in intra-nuclear proportion between the reference isoform and alternative (truncated or extended) was correlated between the true and generated images (**Supplementary Figure 8C,** r = 0.40, p = 0.03). These isoform-specific localization changes can arise when alternative translation initiation affects the inclusion of N-terminal targeting sequences in the final protein. For example, the canonical isoforms of PCBD2 and PPA2, have a predicted N-terminal mitochondrial targeting signal, which the truncated isoform loses^32^. For PCBD2 and PPA2, truncation of the N-terminal region leads to decreased mitochondrial localization in both the experimental and generated images (**Supplementary Figure 8D).** Thus, Vermeer correctly predicts isoform-specific differences in localization despite substantial sequence similarity between isoform sequences and a large domain shift from its pretraining data.

### Vermeer identifies sequence features that determine protein localization

The ability of Vermeer to predict isoform-specific localization patterns suggests that the model has learned the specific sequence determinants of localization.

To determine whether these sequence determinants could be identified from the model’s internal representations, we analyzed the attention-pooling layer of the projector of the model. To condition image generation, Vermeer uses an attention-pooling layer to aggregate per-residue protein language model embeddings. From this pooling layer, we can identify which amino-acids receive high attention weights, and thus, are associated with generation of a particular localization pattern.

We first analyzed whether Vermeer attends to three canonical localization signals using annotations from UniProt: the nuclear localization signal (NLS, mediates import into the nucleus), the signal peptide (SP, mediates translocation into the ER), and the transit peptide (TP, mediates translocation into the mitochondria)^5^. We analyzed three examples of proteins with these localization signals: TBX18 (nuclear protein), CALR (ER protein), and ATP5PO (mitochondrial protein). For these proteins, the attention weights sharply identify the corresponding known localization signals (**Figure 3A, Supplementary Figure 10)** and the model generates the correct localization pattern for the corresponding proteins (**Figure 3B).** To determine whether this observation generalizes across proteins, we analyzed attention profiles for all unseen proteins which have an annotated NLS, SP, or TP in Uniprot. We observed that attention weights for residues overlapping these annotated localization signals are systematically higher than for the rest of the residues in the same protein (median natural-log attention weight inside NLS / outside NLS: -6.23 / -8.82, inside SP / outside SP: -6.51 / -8.40, inside TP / outside TP: -5.86 / -9.42, **Figure 3C)**.

**Figure 3.**
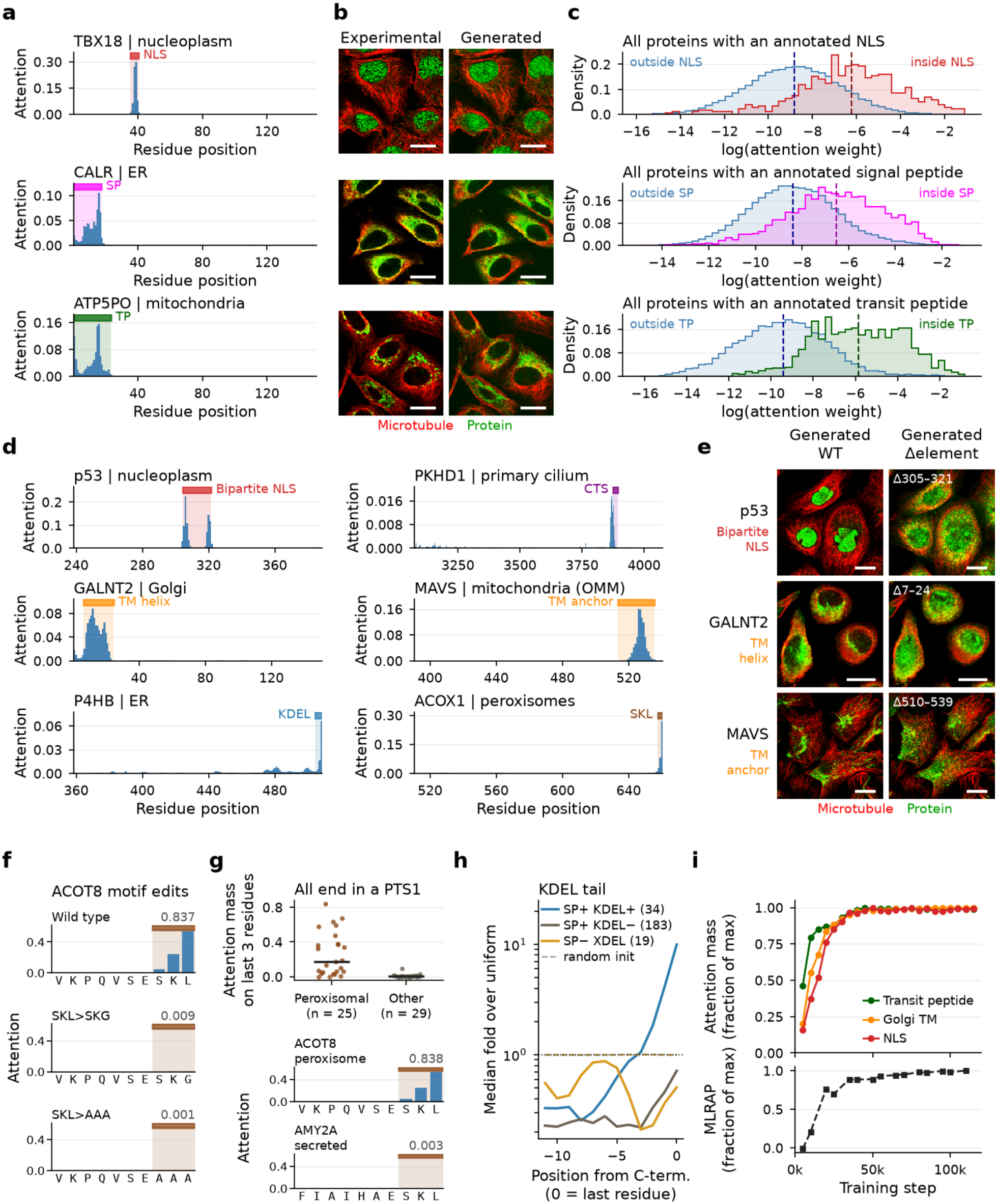
Vermeer identifies sequence features that determine protein localization. **a)** Per-residue attention weights from Vermeer’s protein-conditioning attention pooling for three proteins in the unseen-proteins-split with annotated localization signals: TBX18, CALR, and ATP5PO. Targeting elements annotated in Uniprot are indicated by a colored bar: red, TBX18 nuclear localization signal (NLS), pink, CALR signal peptide (SP), and green, the ATP5PO mitochondrial transit peptide (TP). **b)** Experimental (left) and Vermeer-generated (right) protein stains for the proteins shown in a. Red: Microtubule, Green: Protein of interest. **c)** Distribution of natural-log-transformed attention weights for residues inside (coloured) and outside (blue) the annotated targeting element, pooled over all unseen proteins annotated with that element in Uniprot (NLS, n = 55; SP, n= 158; TP, n = 38). Dashed lines: median of each distribution. **d)** Attention profiles surrounding experimentally characterized targeting elements: the p53 bipartite NLS (top left); PKHD1 ciliary targeting sequence (CTS, top right); GALNT2 Golgi transmembrane (TM) helix cytoplasmic tail - transmembrane domain - stem region (middle left); the MAVS outer-mitochondrial-membrane TM anchor (middle right); the P4HB C-terminal KDEL ER-retention motif (bottom left); the ACOX1 C-terminal SKL peroxisomal targeting signal 1 (bottom right, PTS1). Attention profiles over the full sequences for these proteins are shown in **Supplementary Figure 10**. **e)** Vermeer-generated protein stains for the wild-type (WT) sequence (left) and for the sequence with the known targeting element deleted (Δelement, right) for p53 (top), GALNT2 (middle), and MAVS (bottom). WT and deletion variants are generated conditioned on the same landmark stains. Red: Microtubule, Green: Protein of interest. **f)** Attention profiles over the last 10 residues of ACOT8 for the WT sequence and two variants of its C-terminal PTS1 motif (SKL>SKG and SKL>AAA). **g)** Total attention weight assigned to the last 3 residues for soluble proteins ending in a canonical PTS1. Proteins are grouped by the presence (left) or absence (right) of a UniProt peroxisomal localization annotation (peroxisomal, n = 25; other, n = 29). Horizontal lines: medians **h)** Attention enrichment over the last 12 residues for proteins grouped by the presence of a signal peptide (SP) and a C-terminal KDEL motif (SP+ KDEL+, n = 34), proteins with a signal peptide but no KDEL motif (SP+ KDEL−, n = 183) and proteins with an XDEL tail but no signal peptide (SP− XDEL, n = 19). Enrichment is defined as the fold change relative to uniform attention baseline, for which each residue receives 1/L, where L is the sequence length. The dashed line indicates attention enrichment for a randomly initialized attention head. **i)** Change in total attention weight assigned to targeting elements (top) and localization prediction performance (bottom) over training steps for images from all unseen-proteins (n=9,313 images). Top: median total attention weight assigned to transit peptides, Golgi TM helices and NLSs. Bottom: multi-label ranking average precision (MLRAP) of SubCell classifications for Vermeer-generated stains. Each curve is normalized to its respective maximum. Scale bars, all images: 20 µm

Beyond these three widespread classes of localization signals, Vermeer assigned higher attention scores to a wide variety of localization signals with different sequence properties and mechanisms, some of which are rare in the training data. These include, for example, the bipartite NLS in p53 (mediating localization to the nucleus)^34^, the ciliary targeting sequence in PKHD1 (mediating localization to the primary cilium)^35^, the transmembrane helix of the CTS domain in GALNT2 (mediating localization to the Golgi)^36^, the transmembrane anchor in MAVS (mediating localization to the mitochondrial outer membrane)^37^, the KDEL motif in P4HB (promoting retention to the ER), and the peroxisomal targeting signal 1 in ACOX1 (mediating localization to the peroxisome)^38^ (**Figure 3D, Supplementary Figure 10)**.

Having established that Vermeer preferentially attends to known protein targeting signals, we next asked whether these sequence elements functionally contribute to the model’s localization predictions. We performed *in silico* mutagenesis by deleting UniProt-annotated targeting signals and generating images for wild-type and mutant sequences conditioned on the same landmark stains and evaluated the generated images using SubCell. For example, deleting the bipartite NLS in p53 decreased SubCell’s predicted probability of nuclear localization from 0.79 to 0.50 (**Figure 3E)**. Deleting the transmembrane domain in GALNT2 decreased SubCell’s predicted probability of Golgi localization from 0.26 to 0.06. Deleting the transmembrane domain in MAVS decreased SubCell’s predicted probability of mitochondria localization from 0.71 to 0.15, recapitulating experimental findings that removing this domain causes MAVS to localize to the cytosol^37^. Notably, this behavior emerges despite being trained only on data from wild-type protein sequences in the HPA. Vermeer’s attention profiles were also sensitive to more subtle sequence perturbations. For example, mutating the SKL motif in ACOT8, a peroxisomal-localizing protein, to either SKG, changing a single amino acid, or to AAA, changing all three, removed attention on the motif (**Figure 3F)**.

Intriguingly, Vermeer’s attention to sequence motifs is also contextual on the rest of the protein sequence, suggesting that the attention profile is more than a simple pattern matcher. For example, proteins that localize to the peroxisome, as annotated in UniProt, have high attention on the peroxisomal targeting signal (‘SKL’ sequence). In contrast, proteins that do not localize to the peroxisome, but also end in the ‘SKL’ sequence, do not have high attention on these residues (**Figure 3G).** Similarly, Vermeer assigned greater attention to C-terminal KDEL-like motifs, contextually dependent on whether the protein also contained a N-terminal signal peptide (SP, attention enrichment over the final 4 amino acids > 1 only for SP+KDEL+ proteins, **Figure 3H**). While the signal peptide mediates translocation into the ER^39,40^, the KDEL-motif enables proteins that escape to the Golgi to be recognized by the KDEL receptor and retained in the ER^41^. Thus, Vermeer’s context-dependent attention on the KDEL motif is consistent with the biological requirement for proteins to enter the secretory pathway to interact with the KDEL receptor. These results suggest that Vermeer has learned context-dependent relationships between protein sequence features and localization, extending beyond the recognition of individual targeting motifs.

Vermeer’s attention scores are produced by a single query vector which is shared across all amino-acids and proteins. During generative training on microscopy images, this query vector is learned to preferentially weight sequence features relevant to localization, coinciding with improvements in localization prediction. For example, attention mass at several annotated targeting regions (NLS, transit peptide, and transmembrane domains in Golgi-localizing proteins) increases during training, along with improved performance on generating images that capture the correct localization class (**Figure 3I)**. We note that throughout we only use annotated labels of localization signals and localization classes to evaluate Vermeer and never as input or a training signal to the model.

### Identifying previously unannotated protein localization signals

We next sought to systematically nominate uncharacterized sequence determinants of protein localization across the proteome using the attention mechanism of Vermeer. We examined all non-cytosolic proteins that have no annotated targeting signal in UniProt where the model’s predicted label (from SubCell) agreed with the true label (2,754 proteins), and identified proteins which have a sharp attention peak in the interior of the protein (915 proteins) and whose deletion disrupts the predicted localization (322 proteins, **Methods).** Of these 322 proteins, 236 were nuclear localizing proteins (**Supplementary Table 1**). Among these nuclear proteins, we identified 7 non-canonical nuclear localization signals, which are not annotated in Uniprot, but are reported in the literature, such as a putative NLS in ESRP1^43^ (**Supplementary Figure 11A)**. We also identified 146 examples which appear to be putative nuclear localization signals (based on an NLS prediction tool, cNLS^44^, cNLS score ≥ 3.0) but are unannotated in UniProt, such as in L3MBTL4 and SNX20 (**Supplementary Table 1, Methods)**. Finally, we identified 83 examples of potentially novel, non-canonical nuclear localization signals for proteins (**Supplementary Table 1**) which cNLS did not predict (cNLS score < 3.0). Three examples are in the genes FAM219B, IMPA2, and TTC13. In all of these cases, the attention profile sharply annotated a reported (or putative) localization signal (**Supplementary Figure 11A)**. Furthermore, deleting this signal disrupted the model’s predicted localization, while, in contrast, deleting a part of the sequence with low attention did not perturb the model’s predicted localization (**Supplementary Figure 11B-C, Methods)**. These results suggest that previously uncharacterized localization signals can be discovered by generative modeling of protein localization and without relying on existing signal annotations.

### Vermeer learns diverse sequence determinants of sub-compartmental mitochondrial localization

After verifying that Vermeer can identify established targeting signals, we performed a systematic investigation of localization mechanisms within a single organelle, the mitochondria. Nuclear-encoded mitochondrial proteins utilize diverse targeting and import pathways to localize to distinct mitochondrial subcompartments, such as the outer membrane, intermembrane space, inner membrane, or matrix. We tested whether Vermeer attends to sequence features associated with these various pathways.

We analyzed Vermeer’s attention profiles for 1,956 proteins which have evidence for mitochondrial localization in either HPA^12^, Uniprot^33^, or MitoCarta3^7^. Across known targeting pathways, Vermeer attended to sequence features associated with mitochondrial import and membrane insertion (**Figure 4A, 4B)**. For example, many mitochondrial proteins carry an N-terminal targeting sequence, the transit peptide, which directs transport through the TOM and TIM23 protein complexes in the outer and inner mitochondrial membranes, respectively^45^. This targeting sequence is typically cleaved after import into the mitochondrial matrix. For proteins imported through this pathway, Vermeer attention was concentrated near the cleavage site of the transit peptide. For other proteins that are inserted into either the mitochondrial outer membrane or inner membrane, Vermeer attention was enriched around transmembrane domains associated with membrane insertion. Thus, for mitochondrial proteins, Vermeer preferentially attends to distinct sequence elements associated with their respective targeting mechanisms.

**Figure 4.**
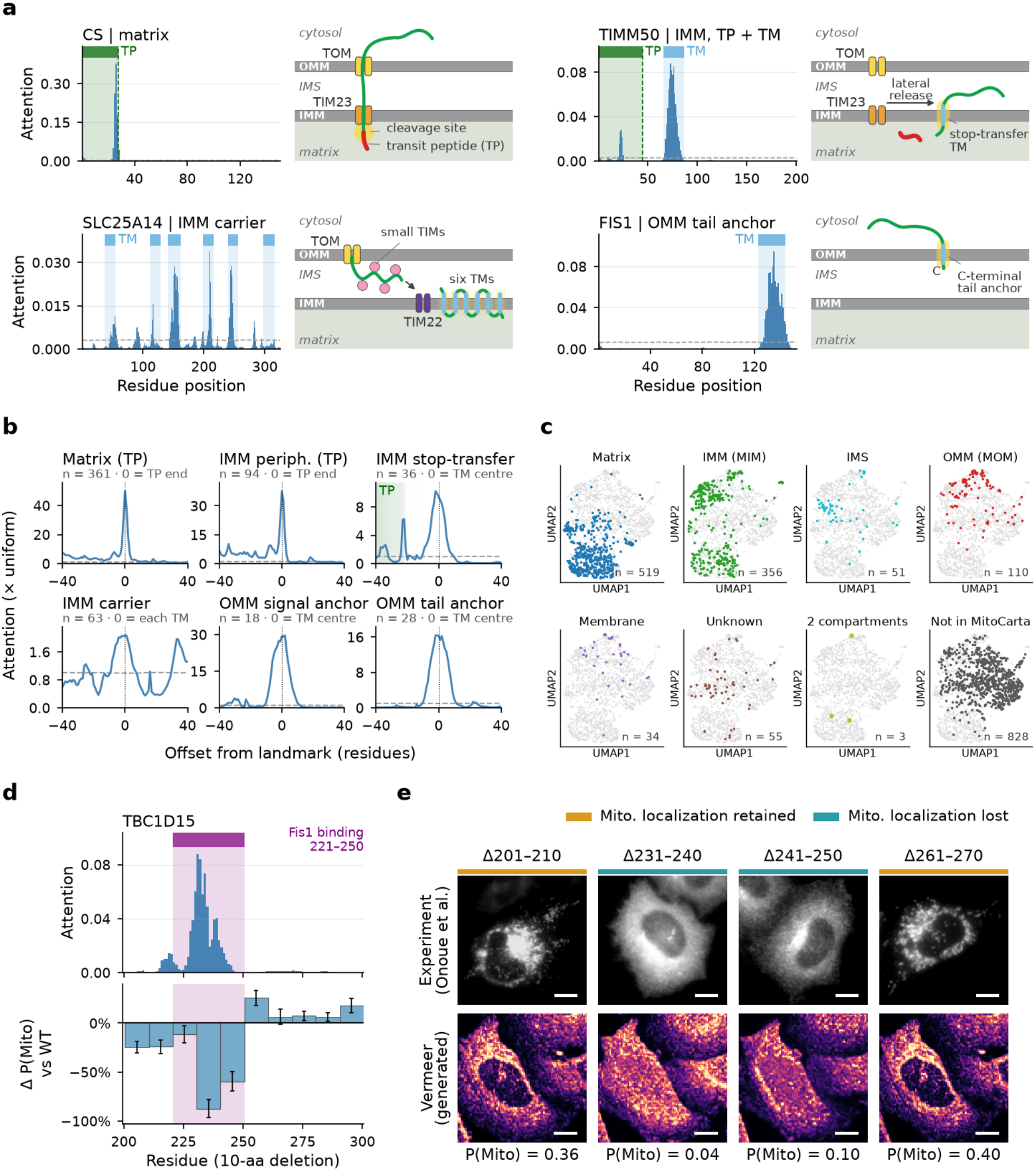
Vermeer captures diverse sequence determinants of mitochondrial targeting. **a)** Four example mitochondrial import pathways, showing the attention profile for a representative protein (left) and a schematic of the import pathway (right) **b)** Mean attention profiles for all proteins assigned to six mitochondrial import pathways, aligned in a ±40-residue window around the relevant targeting element. Attention for each residue is plotted as fold enrichment over uniform attention (1/L, L = protein length). **c)** Uniform Manifold Approximation and Projection (UMAP) of Vermeer’s protein-conditioning token for 1,956 proteins annotated as mitochondrial localizing in either MitoCarta3, HPA or UniProt (Methods). Each point represents one protein, coloured by its MitoCarta3 sub-compartmental annotation. Grey: 828 proteins absent in MitoCarta3. **d)** Top: Attention profile for TBC1D15, with experimentally identified Fis1 binding region (amino-acids 221-250) highlighted in purple. Residue positions refer to TBC1D15 isoform 2 (UniProt Q8TC07-2), consistent with the sequence and numbering used by Onoue et al. Bottom: effect of tiled 10-residue deletions across the indicated region, quantified as the percentage change in the SubCell-predicted probability of mitochondrial localization relative to the wild-type generation. Error bars are ±1 standard error of the mean (s.e.m.) over 16 generations (8 random seeds x 2 fields-of-view). **e)** Experimental images from Onoue et al. (top) and representative Vermeer-generated protein stains (bottom) for four TBC1D15 deletion variants (Δ201–210, Δ231–240, Δ241–250, and Δ261–270), generated from the same landmark stains. Colored bars above each column indicate the localization reported by Onoue et al.: Δ201–210 and Δ261–270 retain mitochondrial and cytoplasmic localization (gold), whereas Δ231–240 and Δ241–250 show decreased mitochondrial localization (teal). SubCell-predicted probabilities of mitochondrial localization, P(Mito), are shown below each generated image. Scale bars: 20 µm, Vermeer generated images; 10 µm Onoue et al. images

We next asked whether these diverse localization mechanisms were also reflected in Vermeer’s internal representations of protein sequence. For each mitochondrial protein, we computed embeddings from Vermeer’s conditioning token. These embeddings capture how Vermeer transforms the ESM representations to condition its generations. Remarkably, visualization of these embeddings with UMAP^46^ indicated that proteins with the same sub-compartment annotations from MitoCarta3 were closely clustered (**Figure 4C)**. Notably, 156 inner mitochondrial membrane proteins overlapped with matrix proteins, consistent with their shared use of transit peptide mediated import into the matrix space (**Supplementary Figure 12)**. Such proteins peripherally associate with the inner mitochondrial membrane after entering the matrix. These observations demonstrate that Vermeer’s internal representations of protein sequences capture mitochondrial subcompartment identity along with shared sequence features underlying distinct targeting mechanisms.

Beyond canonical mitochondrial import pathways, we further asked whether Vermeer can identify rare, non-canonical mechanisms of mitochondrial localization. To do this, we manually curated examples from existing literature. For example, full-length BID, which is localized to the cytosol, is cleaved by caspase-8 to generate truncated BID (tBID), which associates with the outer mitochondrial membrane^47^. Compared to full-length BID, for the truncated BID sequence, Vermeer placed increased attention on the BH3 domain in the truncated BID sequence, which mediates binding to outer mitochondrial membrane proteins upon cleavage to promote mitochondrial permeabilization as a part of apoptosis^48^ (**Supplementary Figure 13A)**. Compared to full-length BID, Vermeer’s generations of the truncated BID sequence increased predicted mitochondrial localization in 2 of the 3 tested cell-lines (across n=12 independent generation seeds per sequence on one field-of-view per cell line, U2OS p(mito-BID) = 0.049 < p(mito-tBID) = 0.131, two-sided Wilcoxon-rank-sum test p = 6.8e-4; A-431, p(mito-BID) = 0.037 < p(mito-tBID) = 0.100, p = 1.8e-3; U-251MG, p(mito-BID) = 0.075 < p(mito-tBID) = 0.081, p = 0.29**; Supplementary Figure 13B-C)**.

We next asked whether Vermeer could identify sequence elements that mediate protein localization through interactions with organelle-resident proteins. TBC1D15, for example, is recruited to the extra-mitochondrial space by binding to Fis1, an outer mitochondrial membrane protein^49^. Previous experimental studies using tiled deletions of TBC1D15 identified a sequence region from amino acids 221-250 that is necessary for Fis1 binding and mitochondrial localization^49^. Vermeer generated the TBC1D15 protein to be mitochondrially localized, and exhibited a prominent attention peak to this same region in TBC1D15 (**Figure 4D).** By systematically reproducing the tiled-deletions *in silico*, Vermeer recapitulated the experimentally observed effects of sequence deletions on mitochondrial localization of TBC1D15 (**Figure 4D, E).** We note that sequence deletions at other regions of the TBC1D15 sequence also disrupted the model’s predicted localization patterns, inconsistent with prior experiments, although Vermeer did not assign high attention to these regions in the wild-type sequence (**Supplementary Figure 14)**. Thus, it is important to jointly consider attention patterns and *in silico* perturbation experiments when interpreting model predictions. Together, these analyses show that Vermeer identifies a sequence region that mediates localization through binding with an organelle-resident partner, extending beyond classical localization signals and membrane anchors.

Having demonstrated that Vermeer can recover previously characterized mechanisms of noncanonical mitochondrial targeting, we next asked whether the model could refine our understanding of incompletely characterized mitochondrial localization. Here, we examined ACOD1, an annotated mitochondrial matrix protein in MitoCarta3 which lacks a classical transit peptide^7,50^ (**Supplementary Figure 15B).** Previous work has implicated an interaction with the protein OLFML3 in its mitochondrial localization, and sequence deletions identified a broad C-terminal region spanning residues 274-447 as important for this interaction^51^. Notably, Vermeer’s attention profile exhibited a sharp attention peak at residues 271-290, overlapping the N-terminal boundary of this region (**Supplementary Figure 15A)**. *In silico* deletion of these 20 residues reduced predicted mitochondrial localization (SubCell predicted probability of mitochondrial localization is 0.62 for generated stain with wild-type sequence and 0.29 for generated stain with sequence deletion), nominating a more specific sequence element that may contribute to ACOD1 mitochondrial targeting (**Supplementary Figure 15C).** Together, these results illustrate how attention analysis and *in silico* mutagenesis can transform generative predictions of protein localization into testable hypotheses about the sequence determinants of cellular organization.

### Vermeer captures sequence determinants of nuclear condensate formation and organization

We demonstrate how Vermeer learns localization signals that mediate binding to various translocases, importin complexes, and other organelle-specific partners. However, protein localization can also depend on the collective biophysical properties of the protein. For example, sequence properties of intrinsically disordered regions (IDR) in a protein sequence can influence the protein’s interactions with other proteins and cellular environments, affecting the formation of biomolecular condensates^52,53^. These sequence properties include the net charge and the abundance and arrangement of aromatic residues within the IDR^54,55^. We next asked whether Vermeer could be extended to learn these types of sequence–phenotype relationships. Recent advances in optical pooled screening (OPS) have enabled systematic measurements of cellular phenotypes across large libraries of protein sequence variants, providing an opportunity to learn such relationships directly from microscopy images^8,15^.

To investigate Vermeer’s capability to learn the relationship between protein sequence and condensate formation, we leveraged CondenSeq, a recently published OPS dataset across a library of 14,000 GFP-tagged sequences, including natural IDRs in the proteome as well as rationally designed mutants of these IDRs^8^. The dataset comprises three libraries of 66-amino-acid sequences: natural IDR sequences (“natural”, 1,663 sequences), designed variants that alter their amino acid composition (“composition”, 9,221 sequences), and designed variants that rearrange residue positions while preserving composition (“patterning”, 2,801 sequences). For each image, the dataset includes a DAPI stain and a GFP-tagged protein image. Leveraging the channel-adaptive architecture of Vermeer, we fine-tuned the HPA-pretrained model directly on these two-channel images, without explicit supervision on condensate formation or condensate identity. To evaluate generalization to unseen sequences, we divided this dataset into a training and test set, splitting across the natural IDR sequences, to ensure that the test sequences are not similar to the train sequences (test sequences are composed of 333 natural IDRs in addition to 1,761 composition and 757 patterning variants). The median sequence identity between a test sequence and its closest training sequence was 24%, while only 1.1% of test sequences shared >50% identity with any training sequence (**Methods)**.

We generated images for the held out sequences, conditioned on the corresponding DAPI stain. From both experimental and generated images, we calculated the condensate fraction, defined by the original authors based on the fraction of pixels greater than a fixed threshold of GFP intensity (**Methods)**. Across held-out sequences, Vermeer generations were correlated with the experimental images (**Figure 5A**, r = 0.54 in log space), significantly exceeding correlations obtained from randomly paired experimental and generated measurements (**Figure 5B**, permutation test, 10,000 shuffles; null r = 0.00 ± 0.02, z = 29.0; p < 1e-4). Qualitatively, Vermeer-generated images recapitulated the experimental GFP images across varying levels of condensate fraction, ranging from diffuse nuclear signal to prominent condensates (**Figure 5C**). To assess whether the model captures sequence-dependent condensate formation rather than relying on morphological information alone, we generated an additional baseline, wherein we randomly permuted the sequences, generated images conditioned on the DAPI stain with a randomly permuted sequence and compared to the experimental protein image (r = 0.54 versus shuffled r = 0.01, **Supplementary Figure 16A**). We observed that this trend holds across each input library (natural r = 0.40 vs shuffled r = -0.02, composition r = 0.49 vs shuffled r = -0.01, and patterning r = 0.65 vs shuffled r = -0.04) **(Supplementary Figure 16B-D).**

**Figure 5.**
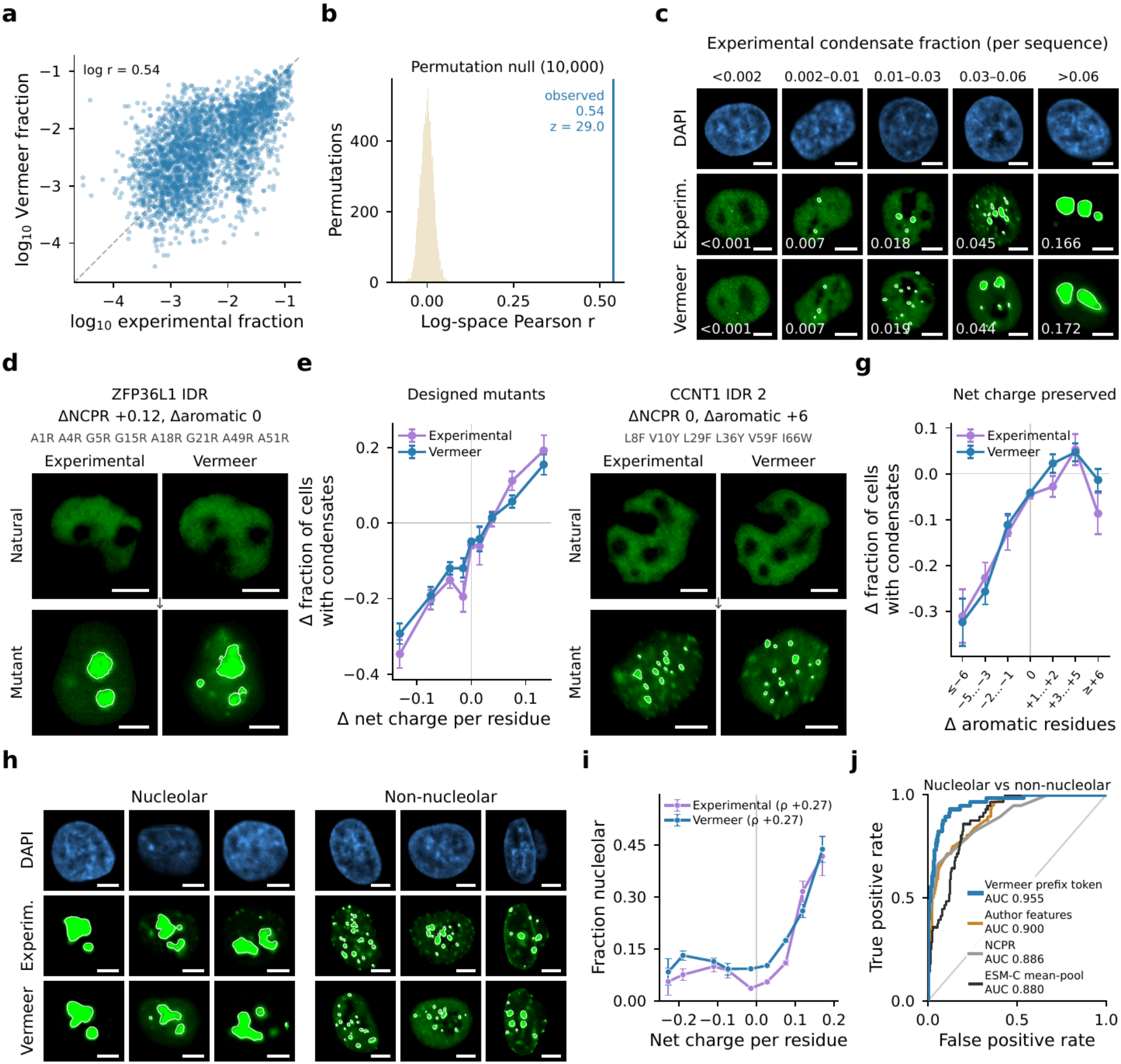
Vermeer learns sequence feature determinants of condensate formation and identity. **a)** Per-sequence condensate fraction from Condenseq (Kappel et al. 2025) calculated from experimental image versus Vermeer generated image, log₁₀ scale. Condensate fraction is the fraction of nuclear pixels whose GFP intensity is above a fixed threshold, averaged over all cells per sequence (**Methods)**. n = 2,851 sequences. **b)** Permutation-based assessment of the correlation between experimentally measured and predicted condensate fractions. Null distribution of log-space Pearson r from generating images across 10,000 random re-pairings of true and generated sequences, with the observed Pearson r as a vertical line (z = 29.0). **c)** DAPI (top row), experimental GFP image (middle row), and generated GFP image (bottom row) across varying levels of condensate fraction (columns). Experimental and generated condensate fraction are labelled in each image. **d)** GFP image for natural IDR sequence in ZFP36L1 (top) and a designed mutant, mutating 8 residues (A1R, A4R, G5R, G15R, A18R, G21R, A49R, A51R) to arginine (+R) resulting in ΔNCPR +0.12. Experimental stain (left) and generated stain (right) **e)** Change in the fraction of cells with at least one condensate (Δf_condensates, **Methods**), mutant IDR minus paired natural IDR, as calculated from experimental stains (purple) and generated stains (blue) binned by change in net charge per residue (n = 1,761 mutants of 23 natural IDRs). Error bars are ±1 standard error of mean (s.e.m.) over sequences. **f)** GFP image for natural IDR sequence in CCNT1 (top) and a designed mutant, mutating 6 non-aromatic residues to aromatic ones (L8F, V10Y, L29F, L36Y, V59F, I66W). Experimental stain (left) and generated stain (right) **g)** Change in the fraction of cells with at least one condensate (Δf_condensates, **Methods**), mutant IDR minus paired natural IDR, as calculated from experimental stains (purple) and generated stains (blue) binned by change in aromatic residue count, using only mutants that preserve net-charge (|ΔNCPR| ≤ 0.001; (n = 1,146 mutants of 22 natural IDRs). Error bars are ±1 standard error of mean (s.e.m.) over sequences. **h)** DAPI (top row), experimental GFP image (middle row), and generated GFP image (bottom row) for representative IDR sequences classified as forming nucleolar condensates (left) and non-nucleolar condensates (right, **Methods**) **i)** Fraction nucleolar versus net charge per residue. Fraction nucleolar is defined for each IDR sequence as the number of cells with at least one condensate classified as nucleolar, divided by the number of cells with at least one condensate (**Methods**) as calculated from experimental stains (purple) and generated stains (blue, n = 2,729 IDR sequences). Error bars are ±1 standard error of mean (s.e.m.) over sequences. **j)** Receiver Operating Characteristic (ROC) curves for linear probes trained to classify nucleolar vs non-nucleolar condensate-forming IDRs and evaluated on held-out, validation sequences (**Methods)**. Linear probes are trained on Vermeer’s protein prefix token (blue, AUC=0.955), five author-defined sequence descriptors (net-charge-per-residue (NCPR), fraction-of-charged-residues, fraction-arginine, fraction-lysine, and fraction-aromatic, **Methods;** orange, AUC=0.900), NCPR only (grey, AUC=0.886), and mean-pooled ESM-C 600M embeddings (black, AUC=0.880). n = 725 sequences (56 nucleolar). Scale bars, all images: 5 µm

We next asked whether Vermeer had learned the biophysical sequence rules governing this process. Through systematic IDR mutagenesis, Kappel et al. identified that the net-charge-per-residue (NCPR) and the number of aromatic residues are highly predictive of condensate formation. We tested whether Vermeer could recapitulate these rules in the unseen mutagenesis library. For each natural IDR sequence, we calculated the fraction of cells with at least one condensate (based on thresholding and masking the image, **Methods**), and compared this to the fraction of cells with at least one condensate in the mutated IDR sequence. Increasing net-charge-per-residue (NCPR) in the mutated sequences increased condensate formation in both the experimental image and Vermeer generations (**Figure 5D-E).** Notably, Vermeer also recapitulated the nonlinear relationship between changes in aromatic residue content and condensate formation, in which increasing the number of aromatic residues, while controlling for NCPR, initially promoted and subsequently reduced condensate formation (**Figure 5F-G).** Similar trends held when using the average condensate pixel fraction as the metric between natural and mutated sequence (**Supplementary Figure 16E-F).**

Beyond predicting overall condensate formation, we asked whether Vermeer learns sequence features that distinguish between types of nuclear condensates. Although IDRs are common to proteins associated with various nuclear condensates, the sequence properties that underlie association with and formation of various condensate types remain incompletely understood^56^. Using an image classifier developed by Kappel et al., we classified experimental and generated images as exhibiting nucleolar condensates, non-nucleolar condensates, or no condensates. Vermeer generated images that recapitulate the sequence-dependent formation of nucleolar versus non-nucleolar condensates (**Figure 5H).** To quantify this relationship, we calculated the fraction of condensate-forming images classified as nucleolar for each sequence. Vermeer reproduced the positive, nonlinear relationship between net-charge-per-residue and nucleolar condensate formation observed experimentally (Spearman ⍴ = 0.27 for both true and generated images) (**Figure 5I).**

We next asked whether Vermeer captures sequence determinants of nucleolar condensate identity beyond NCPR. To address this question, we trained a linear probe on Vermeer’s conditioning token, using the training-set annotations to classify sequences that form nucleolar condensates from those that form other nuclear condensates (**Methods)**. On the held-out images, this probe achieved an AUC of 0.955, outperforming probes trained on sequence features previously defined by Kappel et al., including NCPR alone (AUC = 0.886) or NCPR plus the fractions of charged, lysine, arginine, and aromatic residues (AUC = 0.900). Notably, the classifier also outperformed a probe trained on mean-pooled ESM-C embeddings (AUC = 0.880, **Figure 5J**). This suggests that generative pretraining on images allows for sequence information in the PLM embeddings that is relevant to condensate formation to become more accessible in Vermeer’s learned representation, even in the absence of explicit supervision on condensate identity during image generation training. Together, these results demonstrate that Vermeer learns biophysical determinants of condensate formation and encodes sequence features distinguishing condensate-type in its internal representations. More broadly, these findings illustrate how generative training on large-scale imaging datasets can reveal sequence-phenotype relationships without needing to specify sequence features or phenotypes of interest in advance.

## Discussion

Understanding how information encoded in protein sequence gives rise to the spatial organization of the cell remains a fundamental challenge in cell biology. In this study, we demonstrate Vermeer, a generative model of protein localization in human cells, can be leveraged to investigate the sequence determinants of cellular organization. We find that learning the relationship between protein sequence and spatial localization patterns across thousands of proteins enables the model to predict changes in localization between closely related protein sequences, despite not being explicitly trained on the consequences of sequence perturbations. Furthermore, by generating images rather than predicting discrete compartment labels, Vermeer captures rich spatial features, such as single-cell variability and fine-grained subcellular patterns. The channel-adaptive architecture of Vermeer enables its application to imaging datasets beyond the Human Protein Atlas, supporting both zero-shot evaluation and dataset-specific fine-tuning. Together, these capabilities provide a basis for learning how sequence and cellular context jointly shape protein localization.

One striking observation from our study is the diversity of protein localization mechanisms captured by Vermeer. Proteins achieve distinct spatial distributions through a wide range of molecular mechanisms, including interactions with trafficking machinery, transmembrane insertion, and association with organelle-resident binding partners. Despite the differences in these mechanisms, Vermeer’s attention profiles frequently highlight known localization signals, including rare and non-canonical localization mechanisms. Furthermore, the model’s recognition of individual targeting motifs depends on their broader sequence context (e.g. the presence of a signal peptide in combination with ER-retention motif), suggesting that it captures relationships between sequence elements rather than just recognizing individual localization signals. Furthermore, deleting these localization signals perturbs the predicted localization patterns, consistent with existing literature on these proteins. Thus, through interrogation of these elements using *in silico* mutagenesis, we are able to recover experimentally characterized non-canonical targeting mechanisms and nominate previously uncharacterized sequence determinants of protein localization. These include putative non-canonical nuclear localization signals and a potential OLFML3-binding interface in ACOD1 which may contribute to its mitochondrial targeting. These findings highlight the potential of generative models not only to predict cellular phenotypes but also to guide experimental investigations into the molecular mechanisms underlying them.

Our findings also highlight the complementary roles of protein language model pretraining and generative modeling of cellular phenotypes. While our analysis suggests that protein language models already encode features of localization signals within their sequence representations, generative training on microscopy images provides a means of connecting these representations to rich spatial phenotypes. Unlike supervised models trained to predict predefined annotations of protein function, such as label classifiers of protein localization, generative image models can capture dimensions of cellular phenotypes that need not be explicitly specified during training. In the context of protein localization, these include the relative distribution of proteins across compartments, variation in localization across individual cells, and fine-grained patterns of subcellular organization. Notably, PUPS, the next strongest overall performing model in our study, combines image generation with an auxiliary task that predicts compartment labels from protein sequence, and ablating this task substantially reduces model performance^20^. We speculate that Vermeer outperforms PUPS without relying on supervision from human annotations due to two methodological choices: firstly, pretraining on natural images provides transfer to microscopy images and secondly, modeling discrete latent tokens rather than individual pixels (as PUPS does) leads to more efficient training. More broadly, learning to generate images rather than predict predefined phenotypic features may enable models to capture and subsequently interrogate aspects of cellular biology that are difficult to formalize in advance.

Several challenges remain in developing generalizable models of sequence-dependent protein localization. Although Vermeer predicts changes in localization arising from sequence variation, its performance is lower on unseen proteins compared to seen proteins, and the extent to which it can accurately predict the consequences of individual amino acid substitutions, including disease associated variants, remains unexplored. Furthermore, while morphology provides a rich representation of cells, it only provides a partial view of cellular context. Incorporating complementary modalities such as transcriptomic, proteomic, and protein-protein interaction data, may enable models to capture additional context-dependent mechanisms of protein localization. Integrating these diverse modalities offers a route to improving the ability for models to predict protein localization beyond protein sequence and imaging inputs alone. Finally, although interrogation of generative models through attention analysis and *in silico* mutagenesis provides a means of nominating sequence determinants of localization, experimental perturbations remain essential to establish their biological functions.

More broadly, our study illustrates the potential of generative models of cellular phenotypes as tools for biological discovery. Vermeer provides a framework for conducting virtual experiments on protein behavior within diverse cellular contexts, enabling us to computationally perturb protein sequences, predict the resulting spatial phenotypes, and interrogate the sequence features underlying these predictions. Such experiments could enable systematic investigation of the phenotypic consequences of disease-associated protein variants, providing insights into how genetic variation disrupts cellular organization and function. Coupling virtual experiments with scalable experimental perturbations may enable an iterative process of biological discovery, in which model-derived hypotheses guide experimentation and experimental measurements further refine the models. As efforts to build virtual cells increasingly encompass diverse aspects of cellular organization and function, we envision that their utility will extend beyond predicting cellular phenotypes to enabling new modes of experimentation that uncover the molecular principles governing cellular behavior.

## Supplementary Figures

**Supplementary Figure 1.**
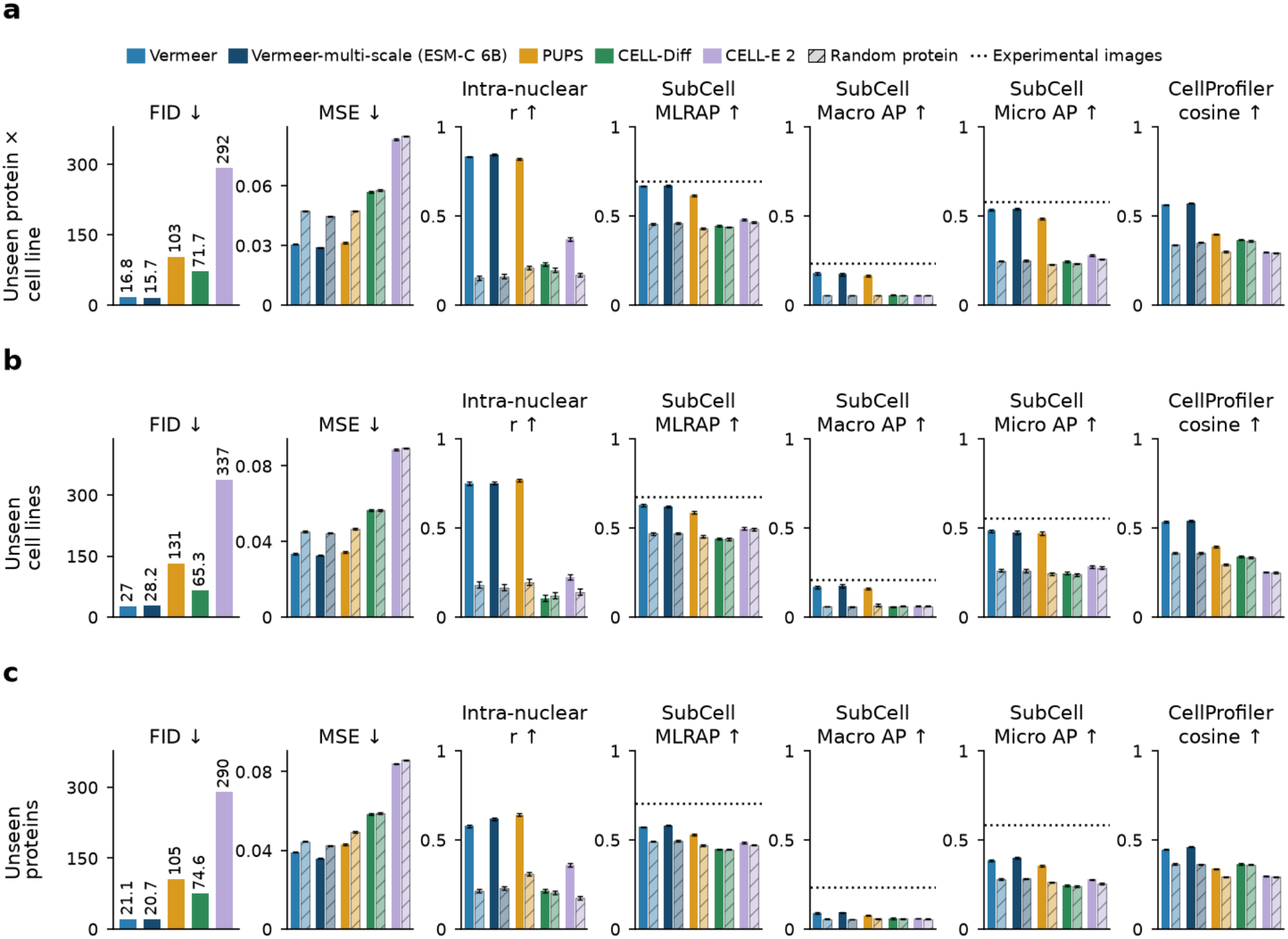
Full benchmarking of Vermeer and state-of-the-art methods on metrics of image quality and biological fidelity. Evaluations for Vermeer, Vermeer-multi-scale, PUPS, CELL-Diff, and CELL-E 2 across all metrics: Fréchet inception distance (FID), mean-squared error (MSE), Pearson correlation of intra-nuclear proportion (intra-nuclear r), SubCell-based localization classification metrics, and cosine similarity of CellProfiler features between experimental stains and model-generated stains (**Methods)**. SubCell classification metrics quantify agreement between localization labels predicted from generated stains versus human-annotated labels in the Human Protein Atlas using multi-label ranking average precision (MLRAP), macro average precision (Macro AP) and micro average precision (Micro AP). All error bars are ±1 standard error of mean (s.e.m.) over images, except for intra-nuclear r which indicates a bootstrap s.e. (1,000 resamples). Benchmarking is shown on **a)** unseen-protein-x-cell-line split (n = 7,323 fields-of-view) **b)** unseen-cell-line split (n = 3,319 fields-of-view) **c)** unseen-protein split (n = 8,042 fields-of-view)

**Supplementary Figure 2.**
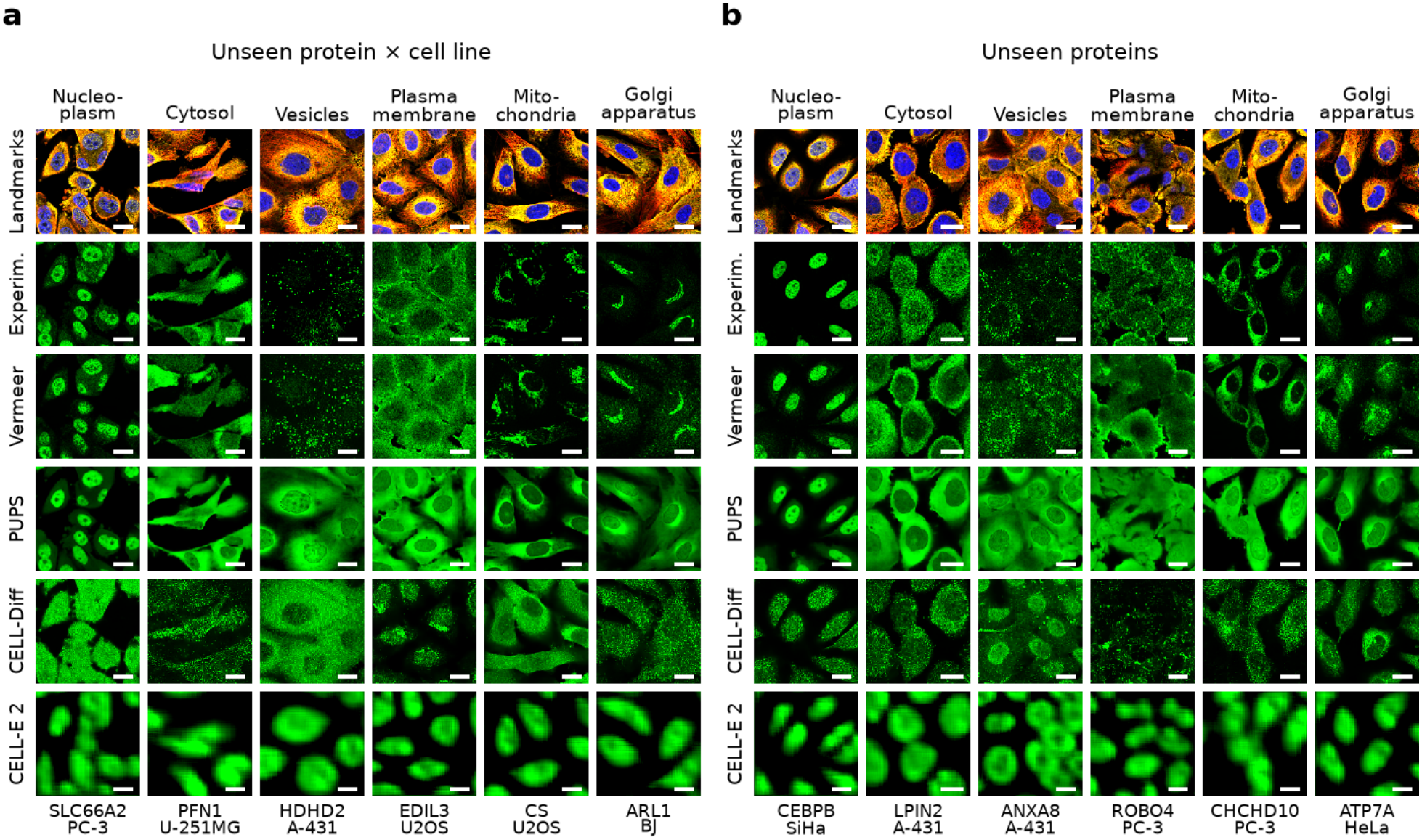
Qualitative comparison of generated protein stains across virtual staining methods. **a–b)** Representative experimental (“Experim.”) and generated protein stains across localization classes for Vermeer, PUPS, CELL-Diff and CELL-E 2, alongside the corresponding input landmark stains. All methods generate protein stains conditioned on the same landmark stains for each example. Examples are drawn from the unseen-protein-x-cell-line split (**a**) and the unseen-protein split (**b**). Top to bottom: landmark stains, experimental stains, Vermeer generated stains, PUPS generated stains, CELL-Diff generated stains, CELL-E2 generated stains. Scale bars: 20 µm

**Supplementary Figure 3.**
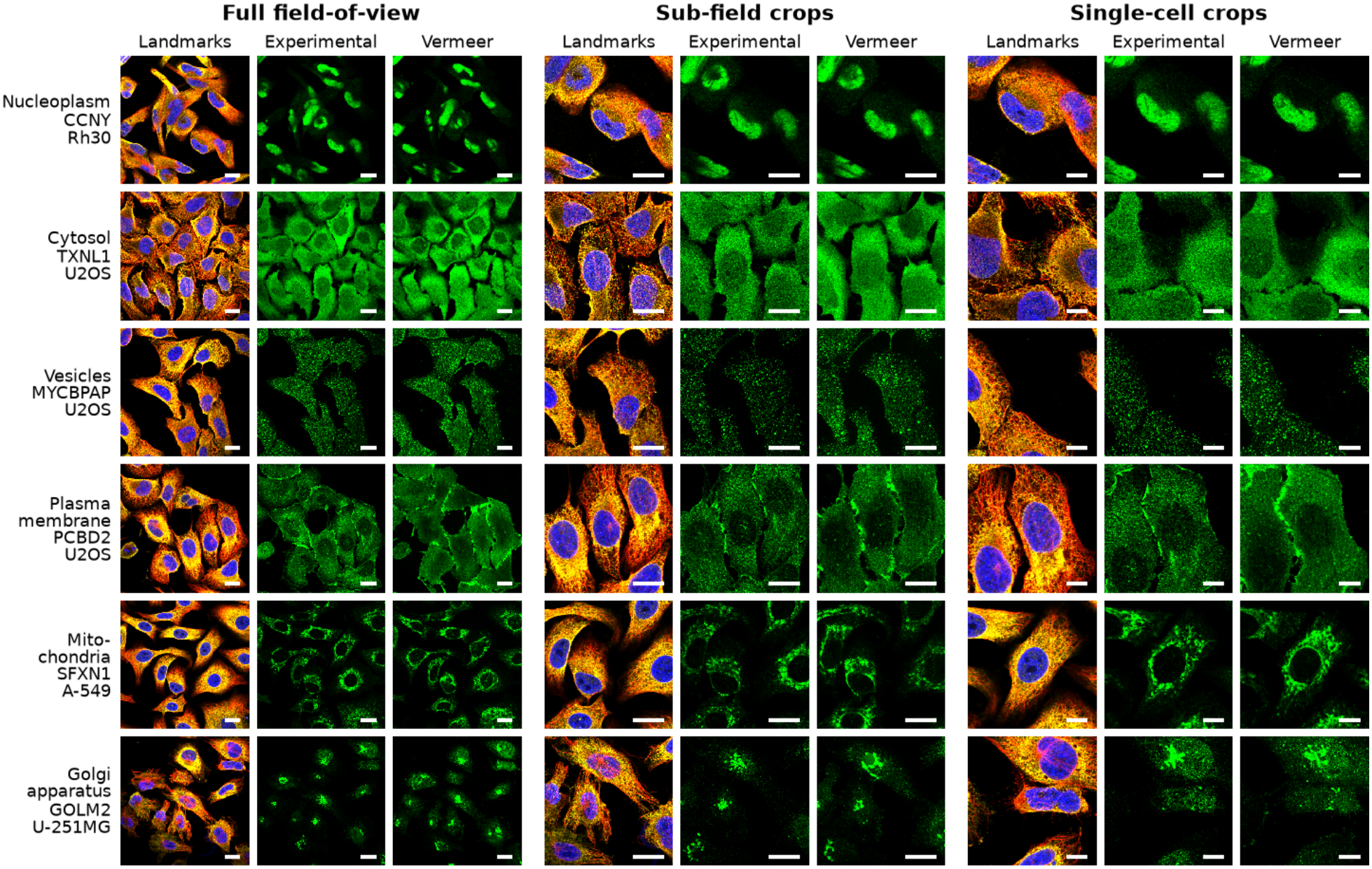
Virtual staining across image resolutions with Vermeer-multi-scale. Representative experimental and Vermeer-multi-scale generated protein stains across localization classes, alongside corresponding landmark stains. Stains across imaging resolutions are generated by the same Vermeer-multi-scale model. All examples are drawn from the unseen-protein-x-cell-line split. Images show full fields of view (FOV, left; 163.8 µm x 163.8 µm, 8x spatial downsampling), sub-field crops (middle; 81.9 µm x 81.9 µm, 4x spatial downsampling), and single-cell crops (right; 61.4 µm x 61.4 µm, 3x spatial downsampling). Within each resolution group, left to right: landmark stains, experimental stains, and Vermeer generated stains. Scale bars: Full FOV 20 µm, sub-field crops 20 µm, single-cell 10 µm

**Supplementary Figure 4.**
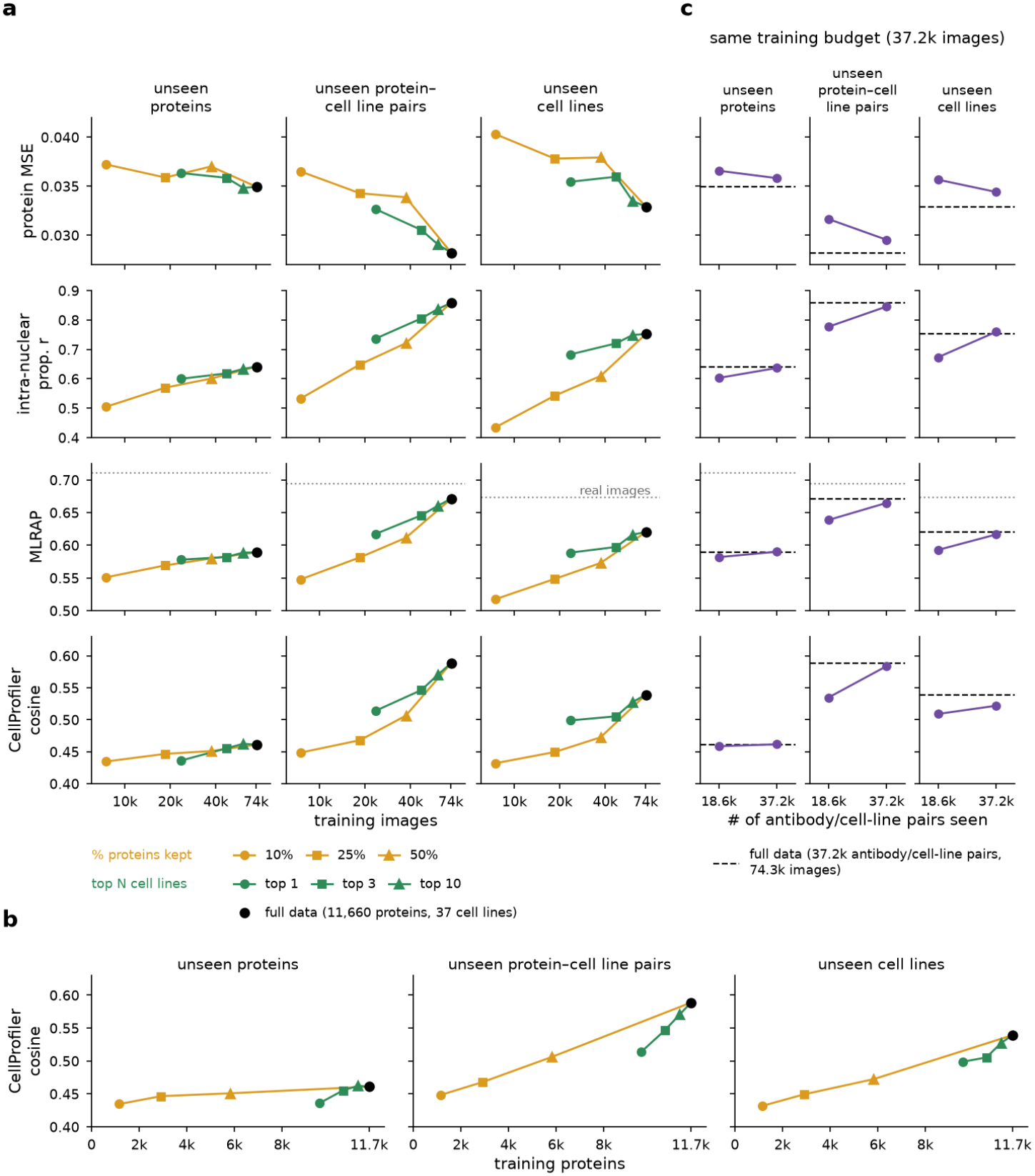
Effect of training data scale and composition on model performance. **a-b)** Evaluation metrics for variants of Vermeer retrained on subsets of the full pretraining dataset using the same optimization procedure and evaluated on the same validation sets (unseen proteins, unseen protein-cell line pairs, and unseen cell-lines). **a)** Evaluation metrics (mean-squared error, PCC of intra-nuclear proportion, multi-label ranking average precision (MLRAP), and CellProfiler cosine similarity) are plotted against the number of training images for models trained on different subsets of the data. Protein subsets: nested random samples of 10%, 25%, and 50% training proteins, each subset includes all 37 cell-lines in the HPA. Cell-line subsets: top 1, top 3, and top 10 cell-lines in the HPA, including all proteins imaged in those cell-lines. **b)** CellProfiler cosine similarity metric for subsets in **a** plotted against the number of training proteins in each subset **c)** Effect of training data diversity at a fixed training dataset size. One model is trained on both fields-of-view for a random half of antibody/cell-line pairs and the second model is trained on one field-of-view for all antibody/cell-line pairs, with each model using half of the images in the full pretraining dataset. The same evaluation metrics as **a** are plotted against the number of antibody/cell-line pairs.

**Supplementary Figure 5.**
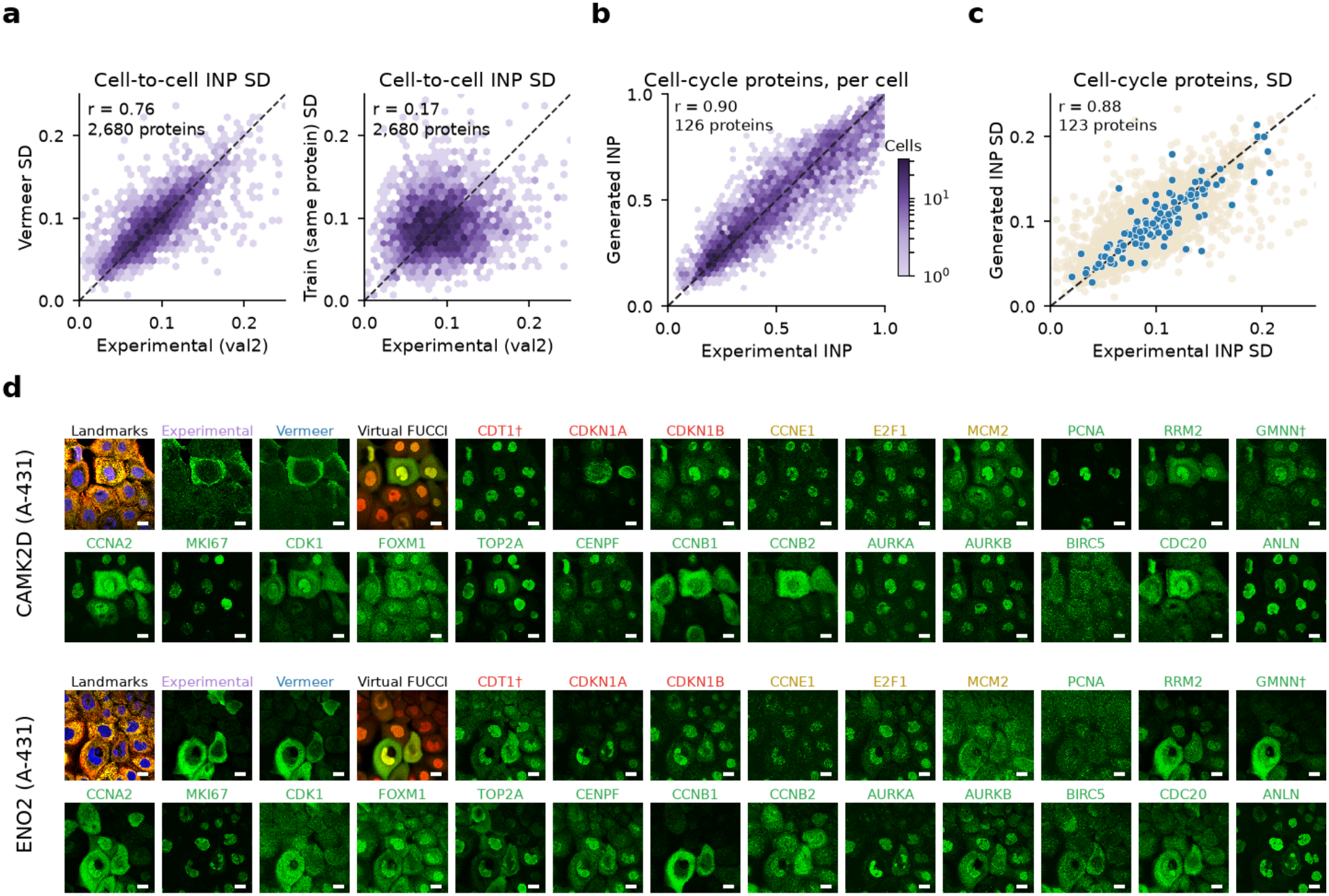
Evaluation of cell-to-cell variability and cell-cycle-dependent protein localization. **a)** Cell-to-cell variability of the intra-nuclear proportion (INP; fraction of protein signal inside the nucleus) for proteins shared between the training split and the unseen-protein × cell-line split (n = 2,680 proteins). Left: reproduction of Figure 2A restricted to this shared protein set, comparing experimental and Vermeer-generated INP standard deviation (SD; Pearson r = 0.76). Right: experimental INP SD in the unseen-protein × cell-line split versus experimental INP SD for the same proteins in the training split (Pearson r = 0.17). For each protein, cell-to-cell SD is computed across cells within each cell line and summarized as the median across cell lines in each split (**Methods**). Dashed line, y=x. INP, intra-nuclear proportion. **b)** Per-cell intra-nuclear proportion from experimental stain versus per-cell intra-nuclear proportion from generated stain, for images in the unseen-protein-x-cell-line split for all proteins labelled as cell-cycle dependent in the HPA. **c)** Standard deviation of the per-cell intra-nuclear proportion in experimental stains versus generated stains from unseen-protein-x-cell-line split for cell-cycle dependent proteins (blue). All proteins, as in **a,** are shown in grey. **d)** Virtual staining of multiple cell-cycle markers onto the same input landmark stains. Cell cycle markers are ordered by expected cell-cycle phase: G1 (red), G1/S (yellow), S/G2/M (green). Virtual FUCCI markers (CDT1 and GMNN) are marked with a cross. Scale bars: 20 µm

**Supplementary Figure 6.**
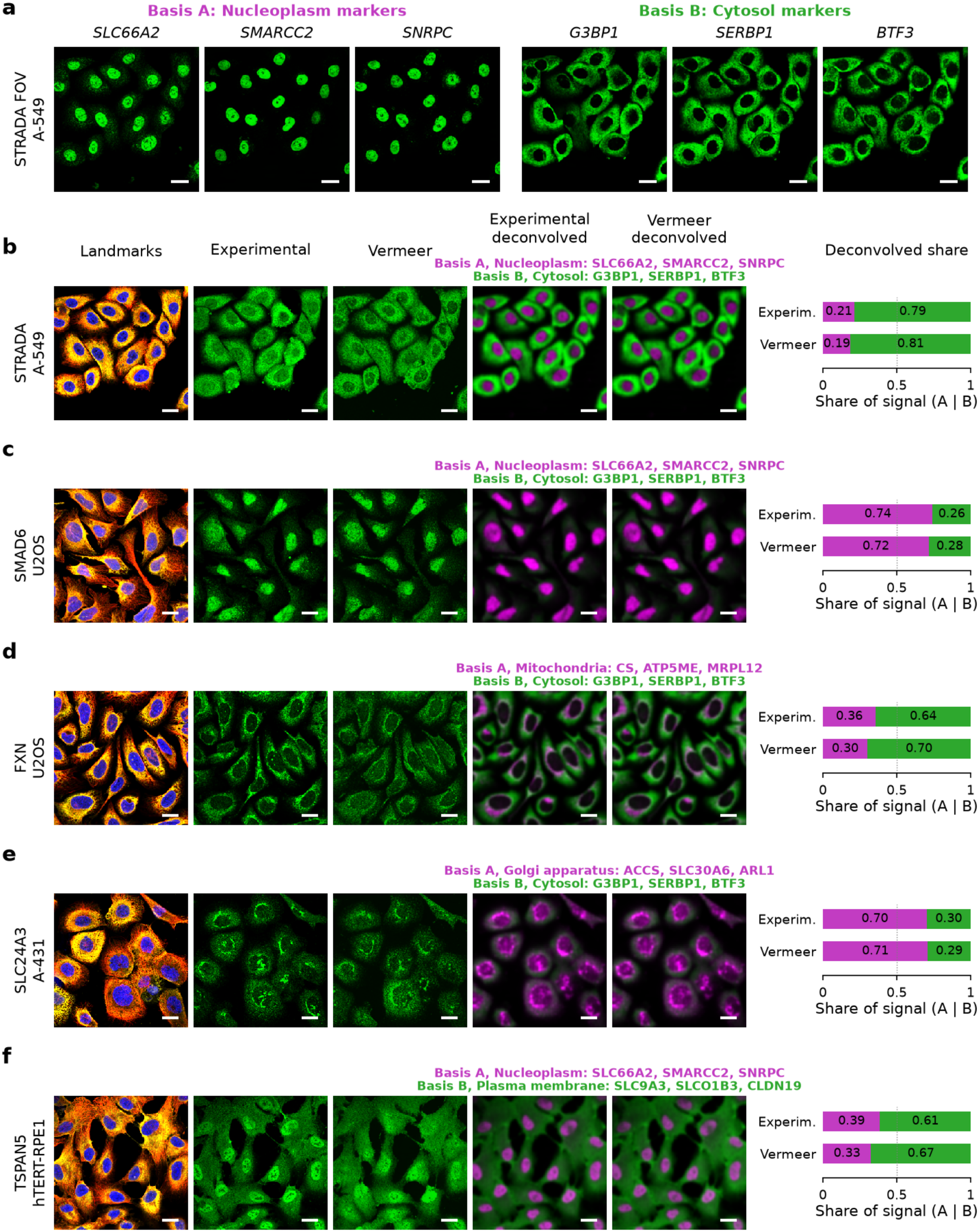
Deconvolving multi-localizing protein stains to quantify relative localization across multiple compartments. **a)** Vermeer generated stains for proteins with a single localization label in the HPA, used as markers of the nucleoplasm and cytosol **b)** Example deconvolution results for STRADA, which exhibits dual localization to the nucleoplasm and cytosol. The experimental protein stain and generated protein stain are regressed as a weighted combination of the averaged marker protein stains (**Methods**). From left to right: input landmark stains, experimental protein stain, generated protein stain, deconvolved experimental protein stain, deconvolved generated protein stain, and learned regression weights for experimental stain and generated stain. **c)** Deconvolution results for SMAD6, with dual localization to nucleoplasm and cytosol **d)** Deconvolution results for FXN, with dual localization to mitochondria and cytosol **e)** Deconvolution results for SLC24A3, with dual localization to golgi and cytosol **f)** Deconvolution results for TSPAN5, with dual localization to nucleoplasm and plasma membrane Scale bars: 20 µm

**Supplementary Figure 7.**
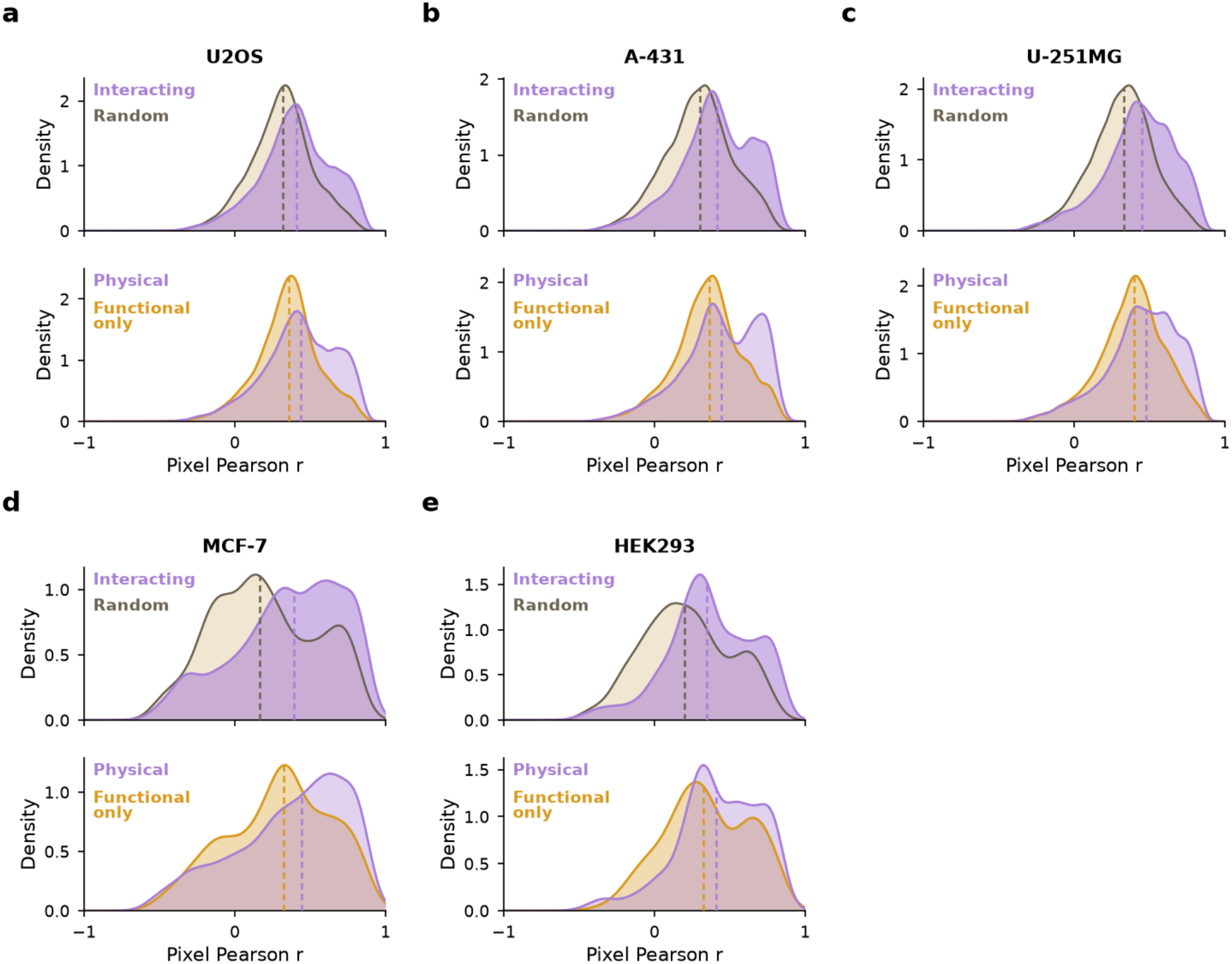
In silico multiplexing across five most prevalent cell-lines in the Human Protein Atlas. **a)** U2OS **b)** A-431 **c)** U-251MG **d)** MCF-7 **e)** HEK293. For each cell-line, all proteins imaged in that cell-line in the Human Protein Atlas are multiplexed onto the same 8 reference fields-of-view. U2OS: 11,831 proteins, A-431: 6,419 proteins, U-251MG: 6,080 proteins, MCF-7: 1,501 proteins, HEK293: 1,189 proteins. Pixel-wise correlation between protein pairs is computed within cell masks (**Methods)**. For each subpanel, top: kernel density of Pearson correlation for high-confidence STRING-interacting pairs (combined STRING score > 850) and random pairs with no STRING link (n = 67,766 interacting/random pairs for U2OS, n = 27,680 interacting and random pairs for A-431, n = 25,025 interacting/random pairs for U-251MG, n = 2,256 interacting/random pairs for MCF-7, n = 1,302 interacting/random pairs for HEK293) Bottom: STRING physical partners (physical-subnetwork score > 700) vs functional-only (combined score > 700 and absent from physical network, n = 46,696 physical / 32,985 functional pairs for U2OS, n = 19,191 physical / 12,565 functional pairs for A-431, n = 17,258 physical / 11,632 functional pairs for U-251MG, n = 1,779 physical / 693 functional pairs for MCF-7, n = 959 physical / 323 functional pairs for HEK293). Dashed line indicates median.

**Supplementary Figure 8.**
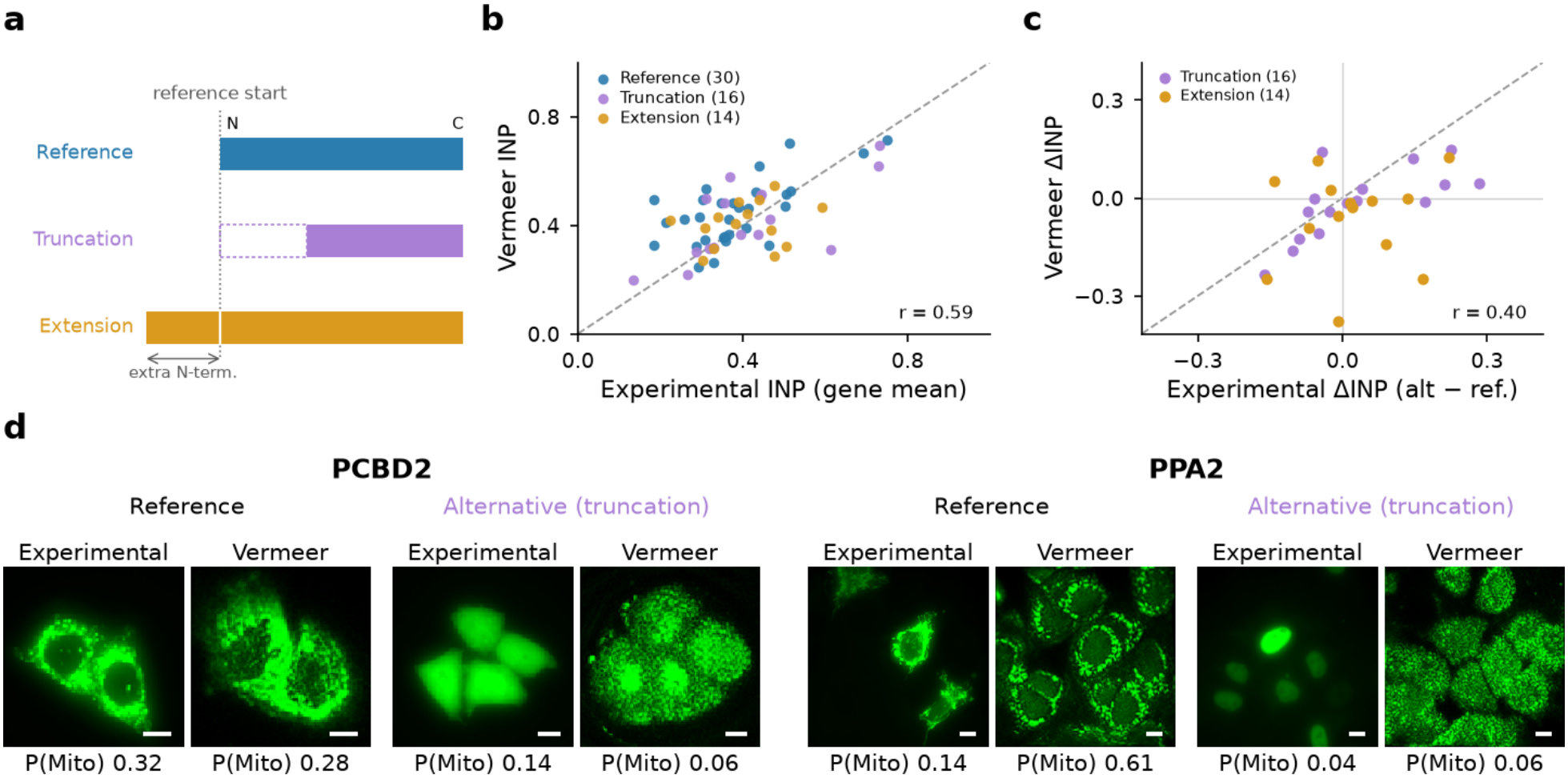
Vermeer predicts the effect of sequence variation on protein localization. **a)** Schematic depicting alternative N-terminal start-codon usage in Ly et al. (2025), illustrating canonical annotated isoforms (blue), N-terminal truncations (purple), and N-terminal extensions (gold). **b)** Per-gene intra-nuclear proportion (INP; fraction of a cell’s protein signal inside its nucleus, averaged over cells per isoform) in experimental versus Vermeer-generated images (n=60 isoforms across 30 genes: 30 annotated, 16 truncations, and 14 extensions; Pearson r = 0.59). Points are colored by isoform category. Dashed line, y=x. c) Per-gene isoform shift (ΔINP, alternative isoform minus annotated isoform) in experimental versus Vermeer-generated images (n = 30 genes: 16 truncations, 14 extensions; Pearson r = 0.40). Dashed line, y=x. **d)** Representative experimental and Vermeer-generated images for N-terminal truncation isoforms of PCBD2 and PPA2 alongside their annotated isoforms. Each GFP-tagged isoform image was generated conditioned on the corresponding nuclear stain and isoform-specific sequence (**Methods**). SubCell-predicted probabilities of mitochondrial localization, P(Mito), are shown below each image. Scale bars: 10 µm

**Supplementary Figure 9.**
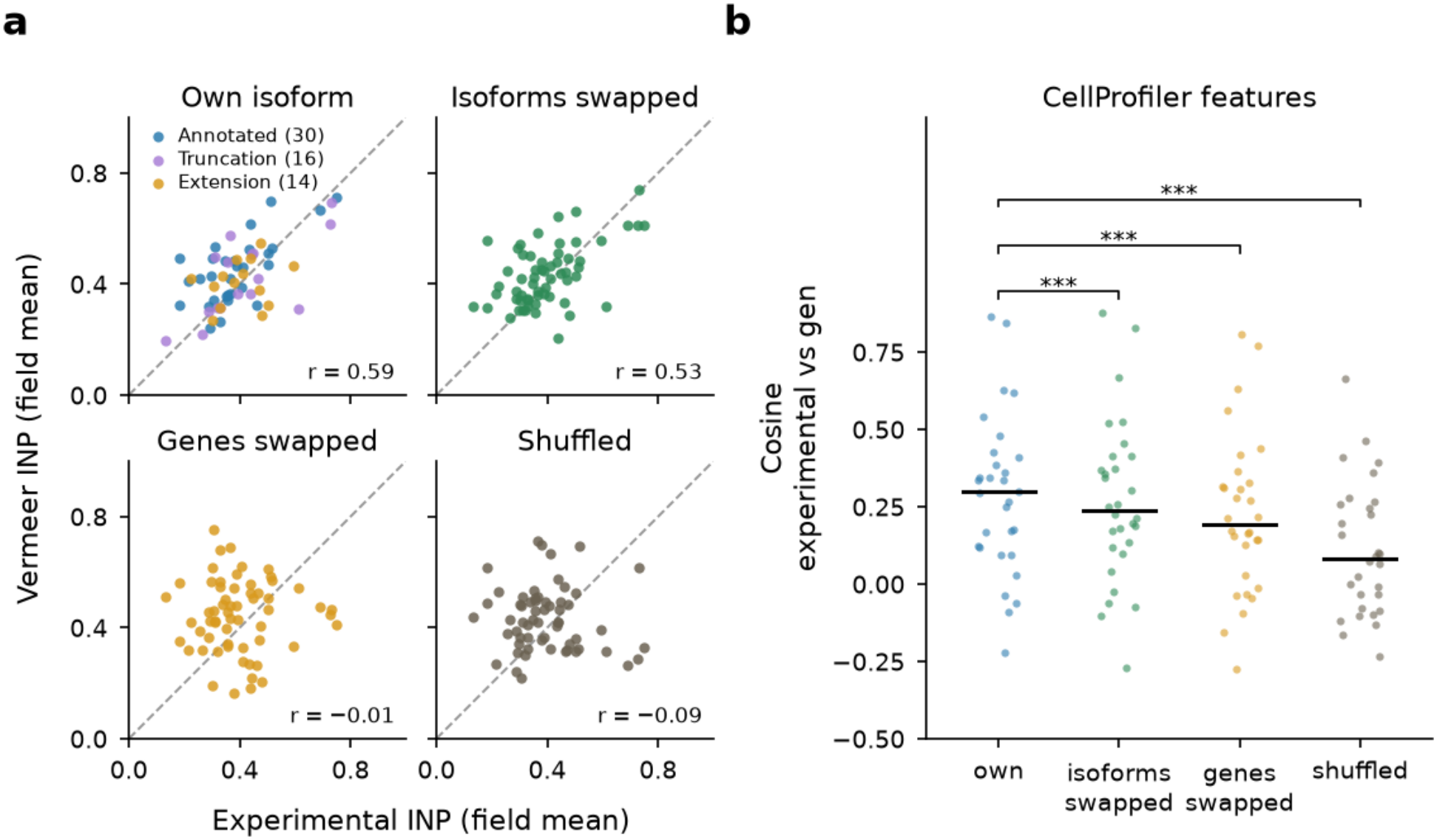
Control experiments evaluating Vermeer’s capability to predict isoform-specific and gene-specific localization. **a)** Reproduction of Supplementary Figure 8B along with per-cell intra-nuclear proportion (“INP”, averaged across cells) for experimental stain versus per-cell intra-nuclear proportion (averaged across cells) for generated stain. Each of the 60 fields-of-view is generated conditioned from the corresponding DAPI stain in 3 ways: with the field’s own isoform (top left), with the same gene’s other isoform (“isoforms swapped”, top right), and with a random gene sequence (“genes swapped”). Shuffled indicates a random pairing of experimental stains and generated stains. **b)** Cosine similarity of CellProfiler features between experimental stain and Vermeer generated stain, using each field-of-view’s own isoform, same gene’s other isoform, or with a random gene sequence (left). *** indicates p < 0.001, one-sided Wilcoxon rank-sum test across generation seeds (own vs isoform swapped, p = 2.8e-7; own vs gene swapped, p = 6.2e-14; own vs shuffled, p = 3.1e-14).

**Supplementary Figure 10.**
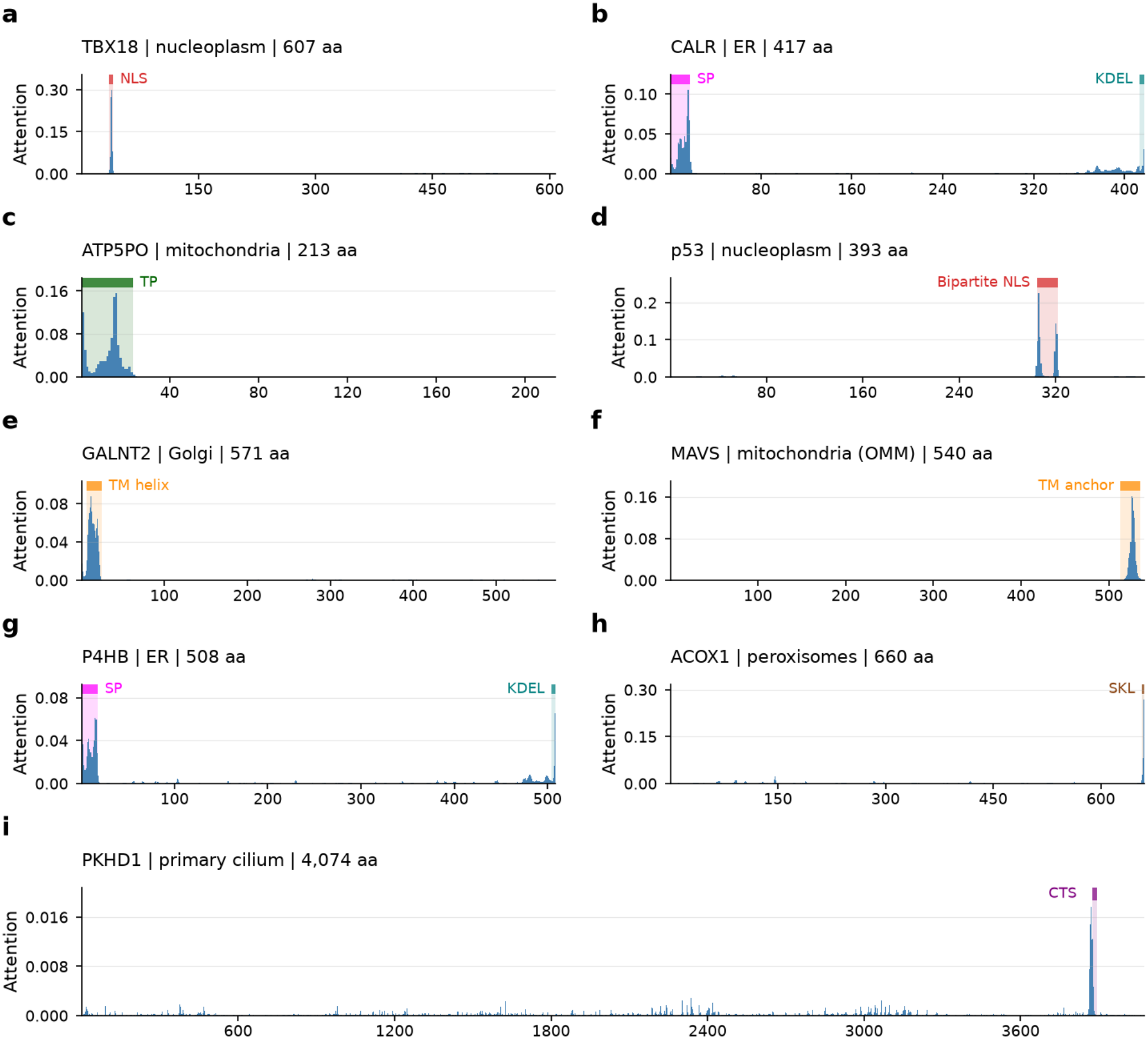
Attention profiles for Figure 3 proteins across the full protein sequence. a) TBX18 b) CALR c) ATP5PO d) p53 e) GALNT2 f) MAVS g) P4HB h) ACOX1 i) PKHD1

**Supplementary Figure 11.**
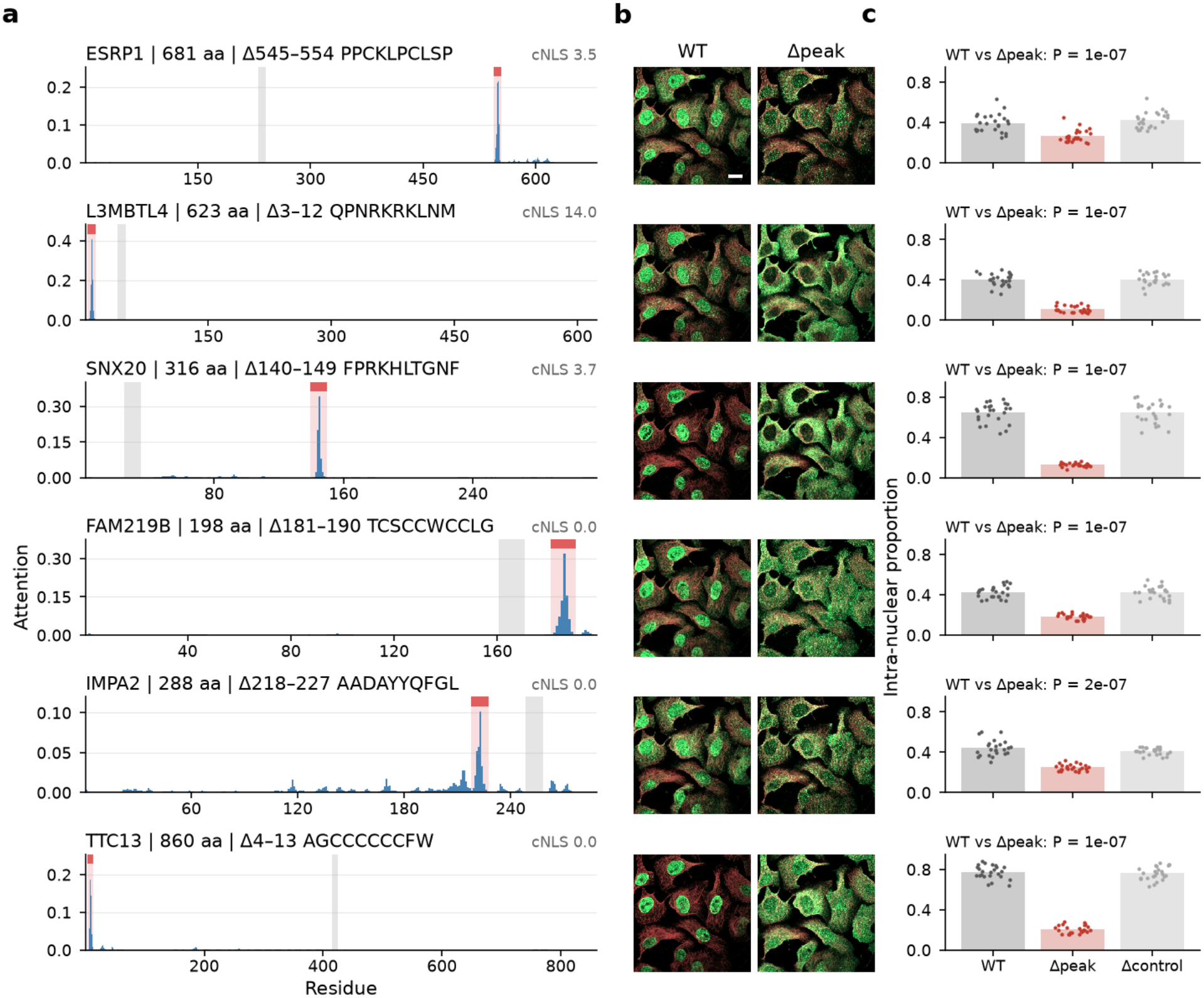
Attention profiling and in silico deletions identify non-classical and potentially novel nuclear localization signals. Attention peaks on non-classical and/or unannotated nuclear localization signals. Representative examples of six nuclear proteins whose sharpest attention peak lies on a non-classical or unannotated import signal. **a)** Wild-type attention profile, with the peak attention window highlighted in red and a length-matched control window in a low-attention region (grey) **b)** Examples of generated stains using wild-type sequence and generated stains with the sequence region overlapping the attention peak (highlighted region in red) deleted (both stains generated from the same input landmark stains). Scale bar: 20 µm. **c)** intra-nuclear proportion of the generated protein for wild-type sequence, attention peak deletion, and control deletion. Each protein is generated 24 times, with 8 generation seeds across 3 held-out fields of view, one from U2OS, A-431, and U-251MG. P-values are calculated from a two-sided Wilcoxon signed rank test between intra-nuclear proportion from generated stains with wild-type sequence and attention peak deletion.

**Supplementary Figure 12.**
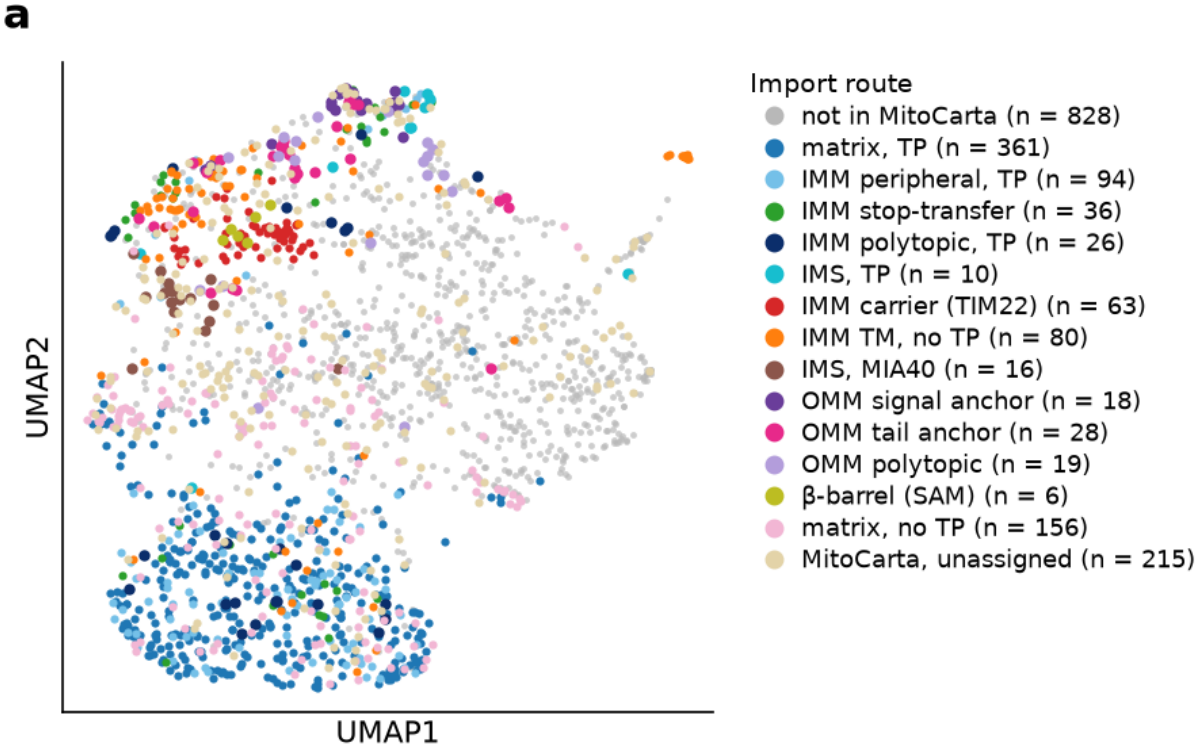
Vermeer’s protein representations of mitochondrial proteins by mitochondrial subcompartment and inferred import pathway. **a)** Uniform Manifold Approximation and Projection (UMAP) of Vermeer’s conditioning token, annotated by MitoCarta3 subcompartment annotation, further stratified by inferred import route based on UniProt annotations of sequence features.

**Supplementary Figure 13.**
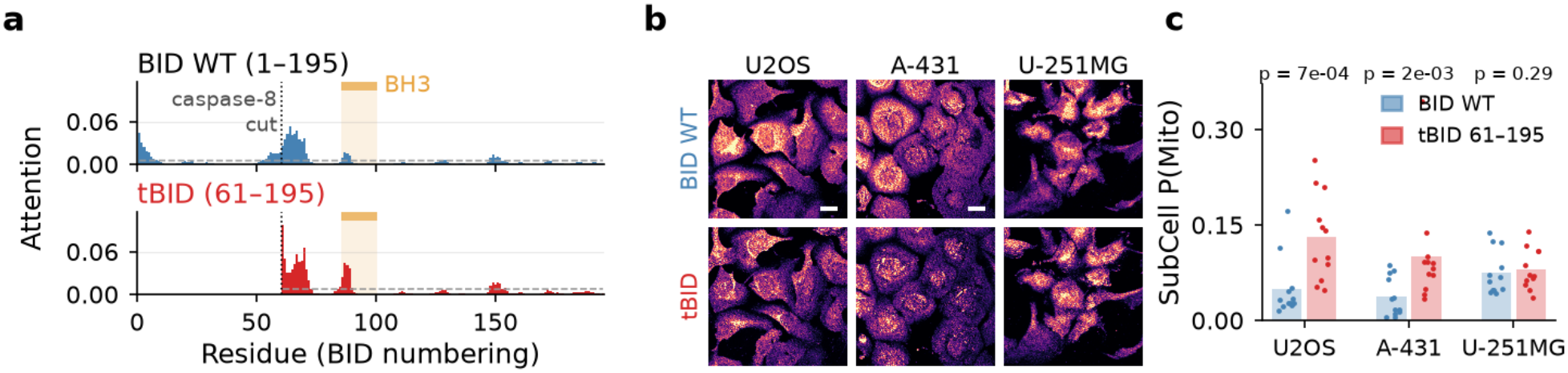
Vermeer predictions for BID and tBID. **a)** Attention profiles for wild-type BID (top) and truncated BID (tBID) (bottom). The BH3 domain is highlighted in amber. Dotted line represents caspase-8 cleavage site for BID. **b)** Generated protein stain for BID and tBID across U2OS, A-431, and U-251MG fields-of-view. **c)** SubCell predicted probability of mitochondria localization for generated stains for BID and tBID across n = 12 generation seeds from each input field-of-view in **b**. P-value is from a two-sided Wilcoxon-rank-sum test between WT and tBID predicted probabilities. Scale bars: 20 µm

**Supplementary Figure 14.**
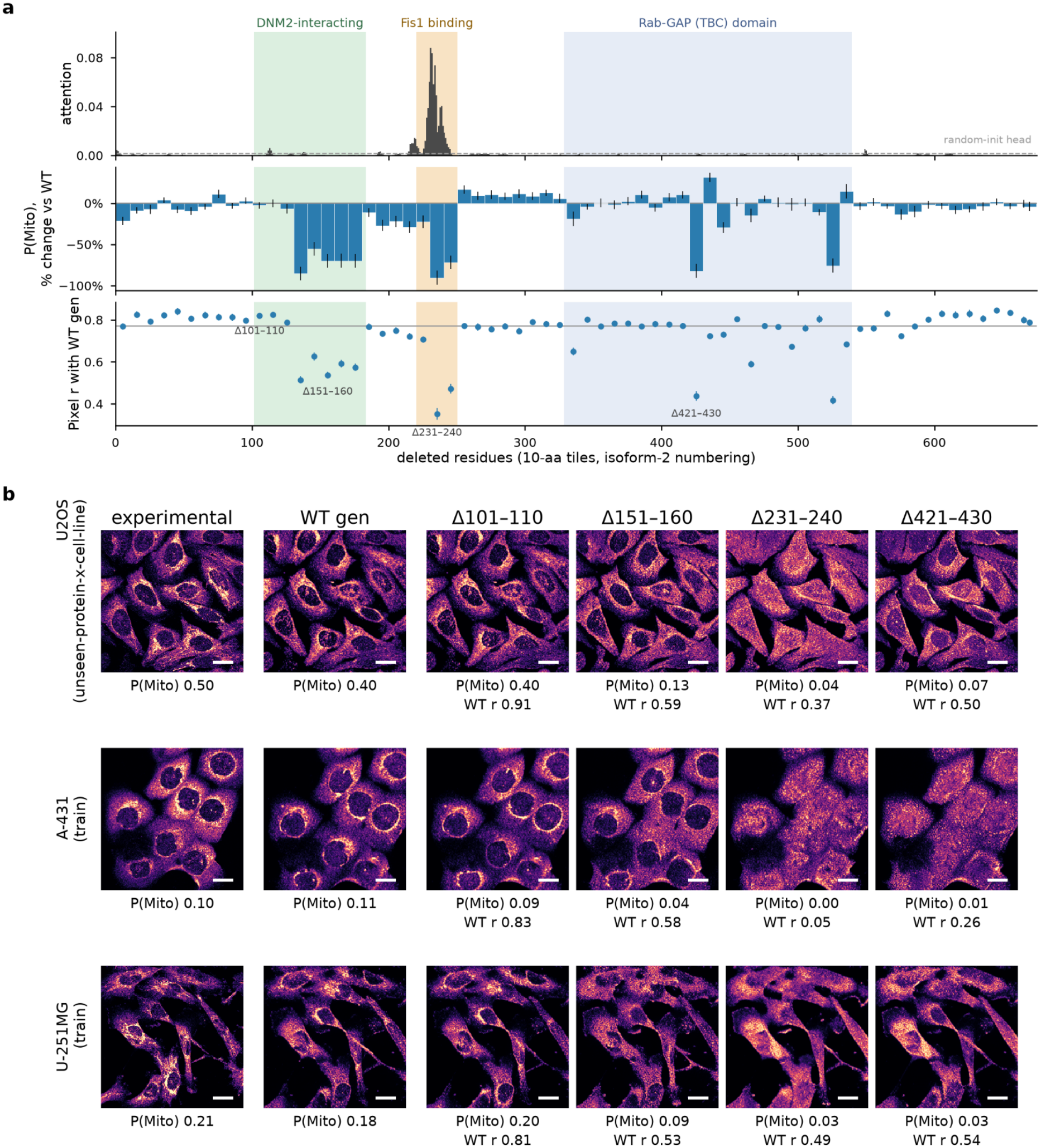
Vermeer predictions for TBC1D15. **a)** Top: Vermeer attention profile for TBC1D15 sequence. Shading indicates the dynamin-2 (DNM2)-interacting region (residues 102–183, green), the Fis1-binding region (residues 221–250, orange) and the Rab-GAP (TBC) domain (residues 329–539, blue). All residue positions refer to TBC1D15 isoform 2 (UniProt Q8TC07-2), consistent with the sequence and numbering used by Onoue et al. Middle and Bottom: Stains are generated for all 6 TBC1D15 FOVs in the HPA, with 5 generations for each FOV for wild-type sequence and tiled 10-aa deletions. Error bars are the s.e.m. across the 30 generations. Middle: change in SubCell predicted probability of Mitochondria localization when each 10-aa tile is deleted, as a percentage of the mean predicted probability for wild-type generation. Bottom: Pearson r between the protein stain generated with the tile deleted and the protein stain generated with the wild-type sequence, computed inside Cellpose-SAM cell masks. **b)** Example generations, from the same landmark stains, for four deletion tiles (Δ101–110, Δ151–160, Δ231–240, Δ421–430), one row per cell line, with the experimental stain and the generation for the wild-type sequence for comparison. U2OS FOV (top row) is in the unseen-protein-x-cell-line split, A-431 FOV (middle row) and U-251MG FOV (bottom row) are in the training split. Scale bars: 20 µm

**Supplementary Figure 15.**
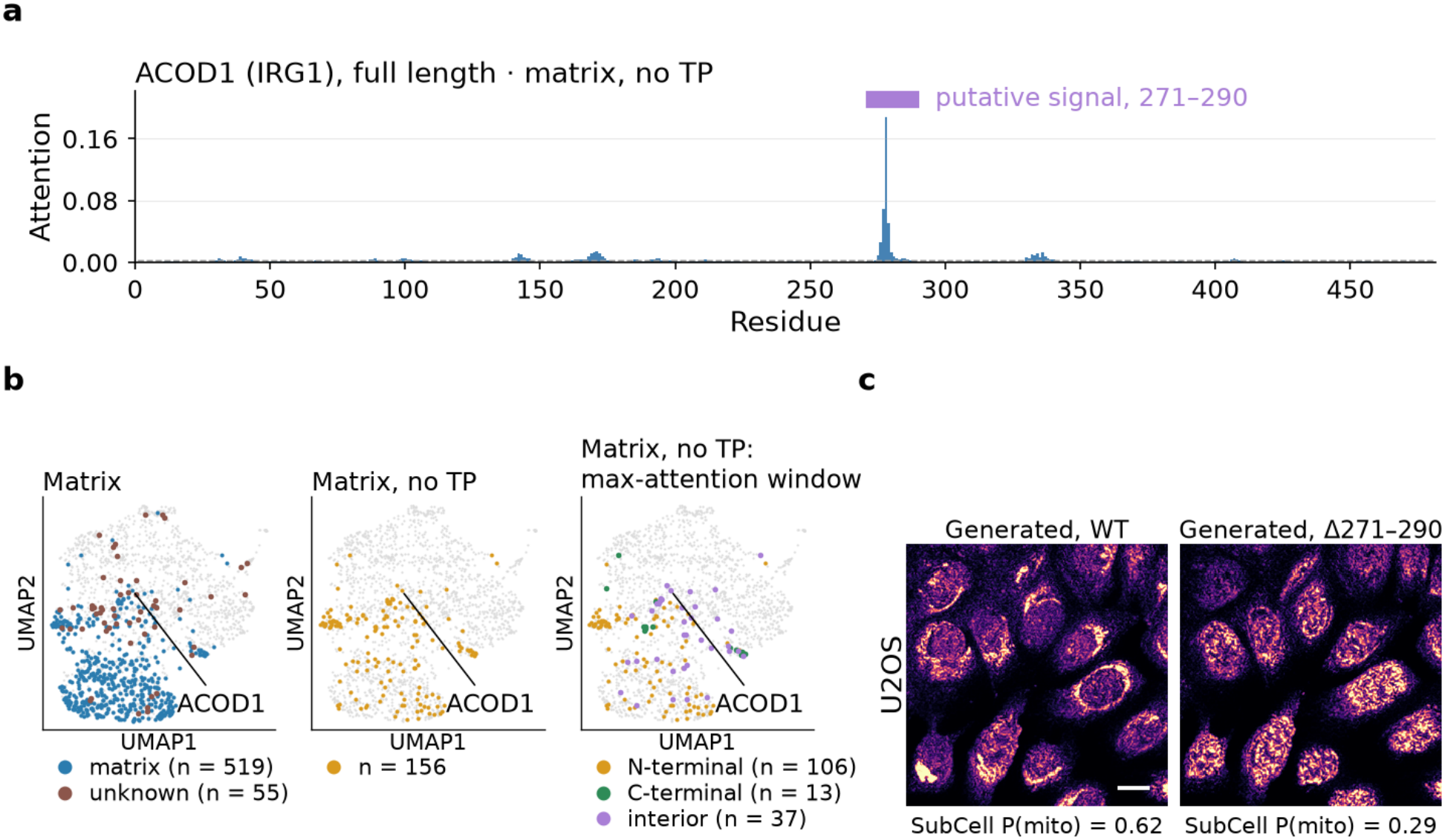
Vermeer predictions for ACOD1. **a)** Attention over full-length ACOD1 (IRG1), an annotated MitoCarta3 matrix protein with no annotated transit peptide. Purple bar marks the sequence window with highest attention. **b)** UMAP of Vermeer conditioning token for 1956 mitochondria annotated proteins as in Figure 4C. Left: Proteins annotated as matrix localizing or unknown localizing in MitoCarta3; middle: Proteins annotated as matrix proteins with no transit-peptide annotation; right: the same proteins stratified by where Vermeer’s maximum attention window sits (N-terminal, defined as within 30 residues of N-terminus, C-terminus, defined as within 30 residues of C-terminus, or interior, the remaining proteins) **c)** Vermeer generated stains for wild-type ACOD1 sequence and ACOD1 sequence with amino-acids 271-290 deleted. SubCell predicted probability of mitochondria localization for these images is labelled below. Scale bars: 20 µm

**Supplementary Figure 16.**
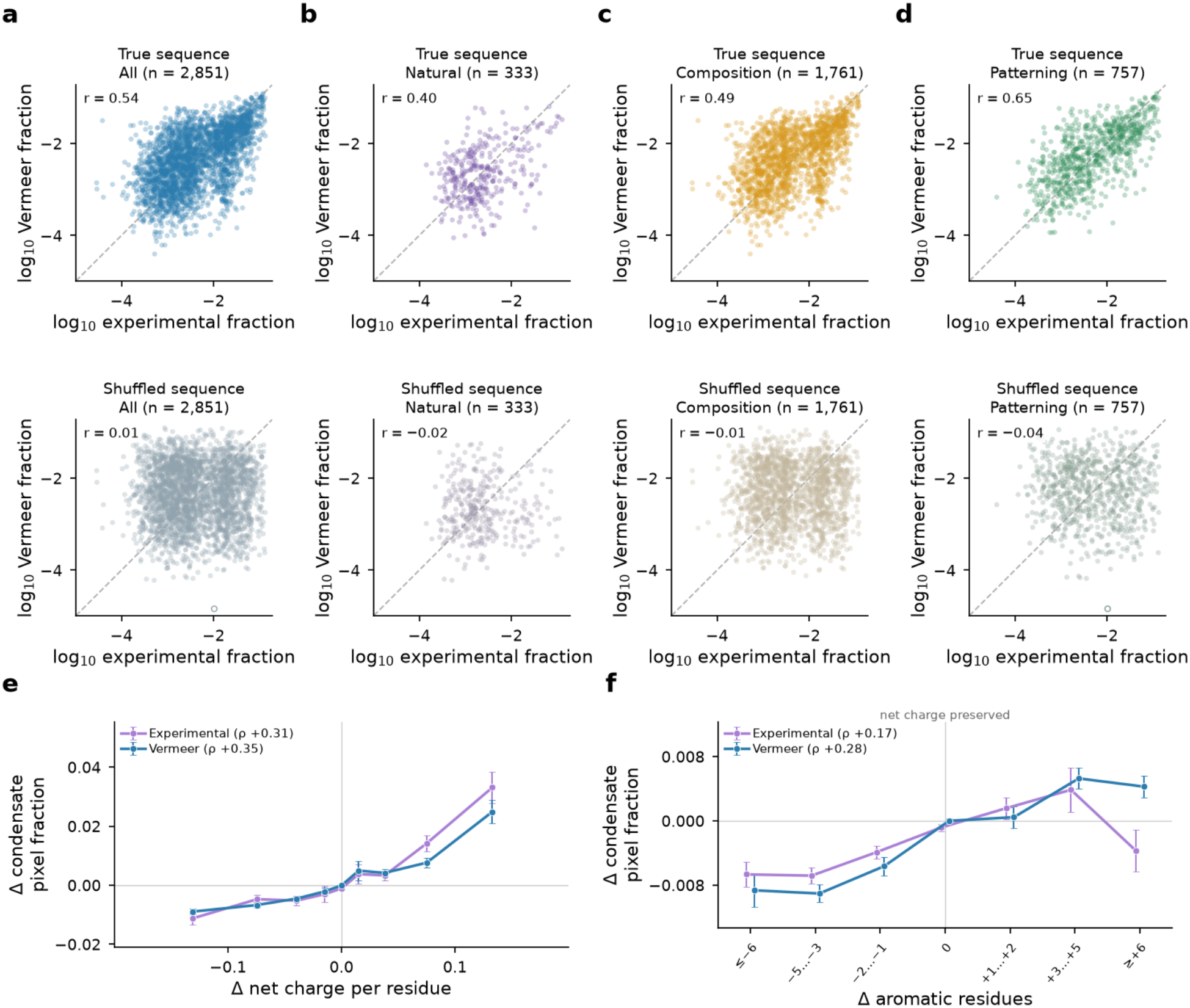
Control experiments to evaluate Vermeer’s capability to predict condensate formation from intrinsically disordered regions. **a)** Reproduction of Fig 5A (top), per-sequence condensate fraction calculated from experimental image versus Vermeer generated image, log₁₀ scale. Condensate fraction is defined as the fraction of nuclear pixels whose GFP intensity is above a fixed threshold, averaged over all cells per sequence (**Methods)**. Per-sequence condensate fractions are also computed for images generated with a randomly permuted input sequence (bottom) and plotted against condensate fraction from the experimental image. **b-d)** Per-sequence condensate fraction calculated from experimental image versus Vermeer generated images for each library (natural, composition, and patterning), using the true sequence (top) and randomly permuted sequence (bottom). Sequences are randomly permuted within each library. **e-f)** Change in average condensate pixel fraction in cells profiled with the mutant IDR sequence minus paired natural IDR sequence, calculated from experimental stains (purple) and Vermeer generated stains (blue), and binned by **e)** change in net charge per residue (n = 1,761 mutants of 23 natural IDRs) or **f)** change in aromatic residue count, using only mutants that preserve net-charge (|ΔNCPR| ≤ 0.001; n = 1,146 mutants of 22 base sequences). Error bars are ±1 standard error of mean (s.e.m.) over sequences.

## Methods

### Human Protein Atlas Data and Preprocessing

We used immunofluorescence images from the Human Protein Atlas (HPA v23). Each field-of-view (FOV) has four channels. DAPI (nucleus), anti-α-tubulin (microtubules), anti-calreticulin (endoplasmic reticulum, ER) and an antibody against the protein of interest.

### Data Splits

Data are grouped by (antibody, cell-line) combination (accounting for the fact that multiple proteins can be targeted by the same antibody in the HPA) and split into training and three validation sets:

- **Unseen-cell-line split** All images from three cell-lines (GAMG, SK-MEL-30 and Hep-G2) were held out as the unseen-cell-line split. These cell-lines are chosen to test increasing difficulties of generalization to unseen cell-lines. GAMG is chosen as a cell-line from the same organ (brain) and cell-type (glioblastoma) as cell-lines in the training data. SK-MEL-30 is from the same organ (skin) but a different cell-type (melanoma) as cell-lines in the training data (carcinoma and keratinocyte are in the train set). Hep-G2 is chosen as a cell-line from an organ (liver) that’s not present in the training data
- **Unseen-protein split** From the remaining pool, proteins were partitioned 90/10 at the protein level so that all FOVs of a given UniProt ID are assigned to exactly one split. The 10% holdout forms the unseen protein split, which contains proteins never observed during training. This partition is stratified on protein-level characteristics: primary localization for single-localizing proteins, and consistency type for multi-localizing proteins (defined from how annotations vary across a protein’s images: proteins whose annotations are identical across all images, cell-line specific, or vary between fields-of-view from the same cell-line). Proteins with ≥90% sequence identity to any training protein (MMseqs2^57^ percent identity; coverage ≥80%) were removed from the unseen-protein split, resulting in 1,228 proteins. Of the remaining proteins, 758 (62%) proteins had no sequence in the train set with detectable similarity. Among the 470 with a hit, the median identity to the closest training protein is 49.1% and 227 had a train protein at ≥50% identity.
- **Unseen-protein-x-cell-line split** From the 90% protein-train pool, we then performed a second 90/10 split, this time at the (protein × cell-line) group level, stratified jointly by cell-line and by protein-level characteristics (primary localization for single-localizing proteins or consistency type for multi-localizing proteins). Proteins may overlap between the final train set and this split, but the specific (protein × cell-line) combinations in this split are unseen during training. Groups whose stratification key appeared fewer than twice were split without stratification.

### Image processing and tokenization

In the HPA, images are acquired as either 1,728x1,728; 2,048×2,048; or 3,072x3,072 pixel images at 0.08 µm / pixel. For each field, we clipped the intensities in each channel independently at the 1st and 99th percentiles and rescaled them to [0, 1].

For training, we resized each field to 282 × 282 pixels (0.49, 0.58, or 0.87 µm/pixel) and randomly selected a 256 × 256-pixel crop from the centre or one of the four corners. We randomly applied a horizontal reflection and rotation of 0°, 90°, 180°, or 270°, using the same crop and transformations across all channels. For validation, we resized each full field to 256 × 256 pixels (0.54, 0.64, or 0.96 µm/pixel).

We encoded each microscopy channel independently with the pretrained LlamaGen^58^ vector-quantized variational autoencoder. We replicated the microscopy channel across the three input planes of the encoder to produce a grayscale image. The encoder reduced each spatial dimension by a factor of 16, producing a 16 × 16 grid of latent vectors. Each vector is quantized to the index of its nearest entry in the 16,384-entry codebook, yielding 256 discrete tokens per channel.

The multiscale variant is trained jointly on full fields, subfields and single-cell crops. At a common input size of 256 × 256 pixels, these images covered 163.8, 81.9 and 61.4 µm per side, respectively, corresponding to 8x, 4x and 3x spatial downsampling (Supplementary Figure 3). During training, we sampled the three scales in equal proportions, so full fields, subfields and single-cell crops each accounted for one-third of training examples.

### Protein sequence conditioning

We condition generation on protein sequence embeddings extracted by ESM-C 600M (for Vermeer) and ESM-C 6B (for Vermeer-multi-scale), protein language models that produce per-residue embeddings of dimension *d*_ESM_600M_ = 1152, *d*_ESM_6B_ = 2560. We use canonical protein sequences as defined by UniProt. Given a protein sequence of length L, we extract embeddings 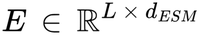 from ESM-C. We pool these embeddings to a fixed size vector, using either attention-pooling (in the case of ESM-C 600M) or mean-pooling (in the case of ESM-C 6B). In both cases, the pooled embedding is projected to the model dimension via a two-layer MLP with GELU activation.

To enable the model to focus on informative regions of the sequence, we employ an attention-based pooling mechanism inspired by DeepLoc 2.0^9^. Given per-residue embeddings 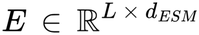 and a learnable query vector 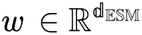 :

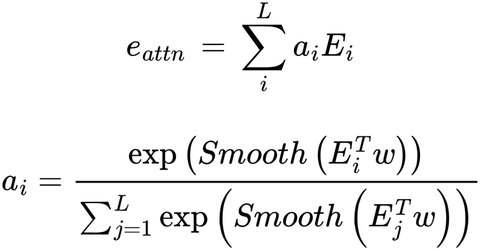

where Smooth(·) refers to a smoothing operation with a Gaussian filter (σ = 2). This incorporates the inductive bias that sequence motifs exist in a contiguous set of residues. The learned, smoothed attention weights *a*_i_ can subsequently be interpreted to identify informative regions of the protein sequence.

### Token Sequence

To model multi-channel microscopy images as a single autoregressive sequence, we “flatten” the image across the channel dimension. We augment the base VQ codebook *V* = {1, . . . , |*V*|} with channel-specific delimiter tokens (start-of-channel, SOC, and end-of-channel, EOC) and a sequence terminator (end-of-sequence, EOS). For a maximum of *C*_max_ channels, the extended vocabulary *V*_ext_ is:

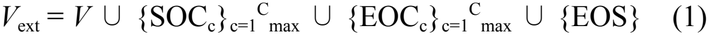

A multi-channel image with *C*_max_ channels is therefore represented as:

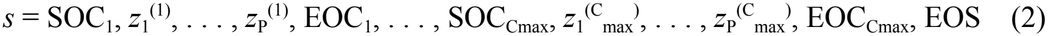

where *z*_i_^(*c*)^ ∈ *V* is the *i*-th VQ code for channel *c*. The delimiter tokens provide an explicit signal of channel identity and enable flexible prompting for the generation of specific channels at inference time. All images share the same delimiter tokens for the protein channel. We additionally use 2D rotary positional embeddings (RoPE)^59^ to encode spatial positions of image patches, using the same spatial coordinate system across channels.

### Model Training

We minimize a standard autoregressive cross-entropy loss. Given model parameters *θ*, conditioning embedding *c*, and a sequence of *t* tokens {s_1_, …, s_t_},

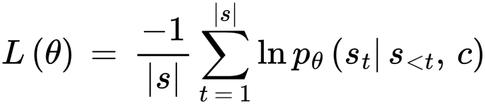

Whereas Vermeer computes this loss across all channels, for Vermeer-multi-scale, the cross-entropy loss is computed exclusively over protein-channel tokens. Both Vermeer and Vermeer-multi-scale are initialized from LlamaGen^58^ checkpoints pretrained on ImageNet class-conditional generation. New learnable embeddings for SOC, EOC, and EOS tokens are initialized from *N*(0, 0.02), and the conditioning embedder is randomly initialized. Both models are trained for 150 epochs with a batch size of 96 and the AdamW^60^ optimizer. A peak learning rate of 1e-4 is used with β1 = 0.9, β2 = 0.95, and weight decay λ = 0.05. Learning rate follows linear warmup for the first 10 epochs, holding peak LR for 15% of the training budget, followed by linear decay. Gradient norms are clipped to 1.0. Training is performed with DistributedDataParallel (DDP) on a high-performance computing cluster.

### Model Inference

We condition on the ESM embedding of the protein sequence and the first C_prefix_ channels and autoregressively generate the remaining protein channel. Sampling uses top-k filtering with k = 2,000 and temperature τ = 1.0. Samples are generated without classifier-free guidance. During inference, the transformer can flexibly generate new tokens given variable initial numbers of channels.

Further details on model architecture can be found in our previous work^16^.

### Evaluation Metrics

We computed the **Fréchet Inception distance (FID)**^23^ between the experimental and generated image sets using the TorchMetrics implementation, which fits a multivariate Gaussian to the Inception-v3 pool-3 features of each set and calculated the Fréchet distance between the distributions. FID captures whether the set of generated protein images is distributionally close to the real set, independent of per-sample pairing.

We additionally calculate the **mean-squared error** between corresponding protein-channel pixels for experimental stains and generated stains on the [0, 1] intensity scale, then averaged this value across fields. We also compute the **cosine similarity between CellProfiler**^25^ **4.2.8 feature vectors** from each experimental image and its paired generated image. We compute CellProfiler features for segmented single-cells across three compartments (nuclei, cytoplasm, and whole cells, by segmenting the nuclear/microtubule/ER channels). For each object, we compute protein-channel intensity, texture, granularity and radial-distribution features (excluding shape features), along with protein–landmark colocalization features (n = 813 features across nuclei, cell and cytoplasm compartments). For each image, per-cell values are median-aggregated per feature, resulting in one feature vector per image. After median-aggregation, for each feature, we compute the median and median absolute deviation (MAD) across the experimental images in that validation split. Features with zero MAD are removed, retaining 794 features for subsequent analysis. We then standardize each CellProfiler feature, *x*, for both generated and experimental images, based on the experimental median and MAD: *z* = (*x* − median) / (1.4826 × MAD). Finally, we clip each feature to a range of ±10. The cosine similarity between the experimental and generated image is computed on these standardized and clipped features.

For the field-level **Pearson correlation of intranuclear proportion**, we segmented the experimental nuclear channel with StarDist2D^61^ (2D_versatile_fluo, Gaussian smoothing σ = 1.0). We applied the same nuclear mask to the experimental and generated protein stains. For each stain, we divided the summed protein intensity within the nuclear mask by the summed intensity across the entire field. We calculated Pearson’s r across matched experimental and generated field-level proportions and estimated its standard error from 1,000 bootstrap resamples. For metrics summarized as means of per-image values, error bars denote one standard error of the mean across images.

We additionally pass the experimental or generated protein channel, together with the experimental nuclear and microtubule channels, to the SubCellPortable classifier^24^, which returns probabilities for 31 localization classes. We compute the following classification metrics:

- **Multi-label Ranking Average Precision (MLRAP).** Computed via sklearn.metrics.label_ranking_average_precision_score. For each sample, it averages, over the true positive labels, the precision among classes ranked at least as high as that label. We define *y*_i_ as the set of annotated labels for image *i* and *s*_i_ the SubCell predicted localization probability vector for image i. *MLRAP*_i_ = (1 / |*y*_i_|) ∑_c∈yi_ *P*_i,c_, where *P*_i,c_ = |{*c*′ ∈ *y*_i_ : *s*_i,c′_ ≥ *s*_i,c_}| / |{*c*′ : *s*_i,c′_ ≥ *s*_i,c_}|. We report the mean MLRAP for both experimental stains and generated stains over samples. MLRAP ∈ (0, 1] with 1 being perfect; it measures whether the true localization classes are close to the top of the ranked probability list.
- **Macro / Micro Average Precision (AP).** Class-averaged area under the precision–recall (PR) curve from sklearn.metrics.average_precision_score. Macro AP averages per-class AP with equal weight, so rare localization classes contribute as much as frequent ones. Micro AP pools all (*y*_i,c_, *s*_i,c_) pairs across classes and samples into a single PR curve, giving weight proportional to class frequency.

### Benchmarking

We retrained PUPS^20^, CELL-Diff^21^ and CELL-E 2^22^ according to their published procedures, following all optimization procedures where specified (including number of optimizer steps, learning rate schedule, batch size, and early-stopping criteria), while using the same image preprocessing and data splits as Vermeer. For CELL-Diff and CELL-E 2, we additionally retrain the latent encoder/decoder using the same image preprocessing as Vermeer on the training split data before retraining the generative model. For each model, including Vermeer, we constructed a sequence control by permuting protein identities within each validation set and generating the target stain from the reassigned sequence and the original landmark images.

### Single-cell variability and cell-cycle markers

For single-cell analyses, we segmented nuclei from the 256 × 256-pixel experimental DAPI image and whole cells from all three experimental landmark channels using Cellpose-SAM^62^. For each cell, we divided the summed protein intensity in its nucleus by the summed protein intensity in the whole cell. We applied identical masks to the experimental and generated stains. For each protein–x-cell-line combination, we calculated the standard deviation of this proportion across cells. We then took the median standard deviation across cell-lines for each protein and calculated Pearson’s r across proteins in the held-out combination set. As a baseline, we compared the same protein-level summaries between experimental training and validation fields. To quantify single-cell intensity variability, we computed per-cell mean protein intensity (rescaled to [0, 1]) over the Cellpose-SAM whole-cell masks for each protein-x-cell-line combination with at least 10 cells. For each combination, we estimated the coefficient of variation (CV) of the per-cell mean protein intensity and summarized each protein’s CV as the median across its cell-lines.

We repeated the cell-level and variability analyses for proteins annotated as cell-cycle dependent in the HPA. To visualize cell-cycle-associated patterns, we generated CDT1 and GMNN stains from the same landmark images and overlaid the two channels in red and green, respectively (Figure 2B). We also generated a panel of markers ordered by their expected cell-cycle phase based on literature^26,30^ (Supplementary Figure 5).

### Localization across multiple compartments

For each of 13,013 proteins, we took the union of its HPA localization labels across fields. We classified a protein as single-localizing if this union contained one compartment and as multi-localizing if it contained two or more. For the 11,994 proteins imaged in at least two antibody-x-cell-line combinations, we calculated annotation consistency as the mean pairwise Jaccard similarity of the label sets across combinations. For two sets, the Jaccard similarity is the number of shared labels divided by the number of distinct labels in their union. To assess localization predictions per image, we calculated the fraction of held-out fields for which all annotated labels occurred among the top k SubCell predictions (k = 1–10). We evaluated experimental and generated stains separately and grouped fields by whether the field itself carried one or multiple annotations (Figure 2D).

For fields annotated with two compartments, we estimated the contribution of each compartment to the protein stain by non-negative least squares. We selected three HPA proteins with a single localization annotation per compartment. The nuclear markers were SLC66A2, SMARCC2 and SNRPC for the nucleoplasm and SNRNP35, NOP2 and PPIL1 for nucleoli. We used G3BP1, SERBP1 and BTF3 for the cytosol and SLC9A3, SLCO1B3 and CLDN19 for the plasma membrane. The organelle markers were CS, ATP5ME and MRPL12 for mitochondria, ACCS, SLC30A6 and ARL1 for the Golgi apparatus and PDIA3, BCAP31 and DERL1 for the ER.

For each of the two annotated compartments, we generated its marker stains from the landmarks in the target field, smoothed each stain with a Gaussian filter (σ = 2 pixels) and averaged the three stains pixel by pixel. We fitted the experimental and generated protein images separately as non-negative linear combinations of the two resulting reference images. We repeated marker generation with five independent random seeds and reported the mean relative contributions and their standard errors across seeds (Supplementary Figure 6).

### In silico multiplexing and protein co-localization

We randomly selected eight reference fields in each of five cell-lines and generated a stain for every HPA protein imaged in that line. The five sets comprised 11,831 proteins in U2OS, 6,419 in A-431, 6,080 in U-251MG, 1,501 in MCF-7 and 1,189 in HEK293. For each protein pair, we calculated the pixel-wise Pearson correlation between generated stains within the Cellpose-SAM cell masks, then averaged the correlations across the eight reference fields.

We compared pairs with a high-confidence STRING^31^ association (combined score >850) with an equal number of randomly selected pairs without a STRING link. In a separate comparison, we defined physical partners by a physical-subnetwork score >700 and functional-only partners by a combined score >700 and absence from the physical subnetwork. We compared the median co-localization of the two groups in each cell-line and assessed the difference against 10,000 permutations of protein identities (Figure 2F and Supplementary Figure 7).

### Attention Enrichment

We extracted normalized residue weights from Vermeer’s protein attention-pooling layer. For unseen proteins with a UniProt-annotated nuclear localization signal (NLS, 55 proteins), signal peptide (158 proteins) or mitochondrial transit peptide (38 proteins), we pooled natural-log-transformed weights separately for residues inside and outside the annotated element, within each signal class (Figure 3C). We defined the attention mass of an element as the sum of its residue weights. For a protein of length L, uniform attention assigns each residue a weight of 1/L. We therefore calculated per-residue enrichment by multiplying its attention weight by L.

### Ly et al. Data Processing

From Ly et al.^32^, we take maximum intensity projections of all field-of-views for the DAPI and GFP channel. We define protein sequences and annotations of localization from Supplementary Table 2 of the paper. We remove fields of extension peptides expressed alone and keep fields for 30 genes, which include both isoforms. Fields were resized from 0.108 to 0.64 µm per pixel (Lanczos), zero-padded to 256 × 256 pixels, and intensity-rescaled to the 1st–99th percentiles.

### Novel Localization Signal Discovery

We screened 20,399 proteins with residue-level attention profiles, of which 13,196 had images in the Human Protein Atlas (HPA). For each protein, we averaged SubCell’s predicted probabilities for the wild-type sequence across fields of view and defined the highest-scoring compartment as the target. We retained 2,754 proteins that lacked a UniProt targeting-signal annotation and whose target was a non-cytosolic compartment annotated for that protein in the HPA.

For a protein of length L, we multiplied each residue’s attention weight by L to express attention as fold enrichment over uniform attention. We appended a zero to each end of the profile so that terminal maxima could be detected. We called peaks with scipy.signal.find_peaks^63^, requiring a height of at least 2 (attention enrichment), a prominence of at least 0.5 and a minimum separation of 7 residues between apices. We classified the highest peak as a single sharp peak if its height was at least 10, its width at half prominence was at most 30 residues and every other called peak with an apex more than 10 residues outside that interval had less than half its height. Of the 1,284 proteins meeting these criteria, 915 remained after excluding proteins whose highest peak fell within the first or last three residues.

We defined the peak deletion window by extending the half-prominence interval by three residues on each side and, where necessary, widening it around the apex to at least 10 residues. As a control, we selected the window of equal length with the lowest mean wild-type attention among windows which were at least 10 residues from both the peak window and the sequence termini. We excluded deletions that left fewer than 30 residues. For each protein, we generated stains for the wild type and variants in which either the peak or control window were deleted. We used one held-out field from each of three cell-lines (U2OS, A-431 and U-251MG) and eight generation seeds per field.

For each of the 24 field–seed pairs, we measured the decrease in SubCell’s sigmoid probability for the target compartment from the wild type to each deletion variant. We defined the peak-specific effect as the decrease after peak deletion minus the decrease after control deletion. A positive value therefore indicated a greater loss of predicted target localization after deleting the peak. We tested the mean of the 24 paired differences against zero using a one-sided sign-flip permutation test (10,000 permutations) and applied the Benjamini–Hochberg correction across proteins separately for each perturbation arm.

We classified predicted localization as disrupted if the deletion contrast had q < 0.1 and its mean across seeds was positive in at least two of the three fields. This yielded 322 hits, of which 236 had nuclear localization annotations. We compared candidate nuclear signals with published experimental evidence and cNLS predictions.

### CondenSeq Preprocessing and Fine-tuning

We used the flat-field-corrected, segmented and barcode-matched single-nucleus crops from CondenSeq^8^, an optical pooled screen of GFP-tagged 66-residue intrinsically disordered regions (IDRs). The screen included natural IDRs, variants with altered amino acid composition and variants with rearranged residues at fixed composition. We excluded nuclei with mean GFP intensity below 100 or above 10,000 arbitrary units and retained sequences represented by at least 30 cells. We min–max normalized DAPI intensity within each nuclear mask. Following Kappel et al.^8^, we calculated the mean and standard deviation of dilute-phase GFP intensity for each nucleus, excluding nucleolar holes. We subtracted the dilute-phase mean from each GFP pixel and divided by the dilute-phase standard deviation, clipped the resulting values to [−2, 8] and linearly rescaled them to [0, 255].

We grouped each natural IDR with all composition and patterning variants derived from it into a single “family”, then partitioned the families 80:20 between training and evaluation. To assess similarity across partitions, we compared each held-out sequence with its closest training sequence by sequence identity. The training partition comprised 11,623 sequences. The condensate pixel-fraction analysis included 2,851 held-out sequences (333 natural IDRs, 1,761 composition variants and 757 patterning variants) (Supplementary Figure 16).

We fine-tuned HPA-pretrained Vermeer on paired DAPI and GFP channels using the pretrained nuclear- and protein-channel delimiter SOC/EOC tokens. For computational efficiency, we randomly sampled 8 cells per sequence for training and up to 64 cells per sequence for evaluation (dataset contains 245 cells per sequence on average, minimum 30 after filtering). We computed the training loss on GFP tokens only. We trained for 25,000 steps with a batch size of 64 and a peak learning rate of 10⁻³, using one epoch of linear warm-up followed by a plateau and linear decay. At evaluation, we supplied the IDR sequence and the corresponding experimental DAPI image to generate each GFP image.

### CondenSeq Evaluation

We calculated the condensate pixel fraction for each nucleus as the fraction of nuclear pixels with GFP intensity greater than 128/255 on the [0, 1] scale. This threshold corresponds to approximately three dilute-phase standard deviations above the mean. We averaged the pixel fraction across cells for each sequence and calculated Pearson’s r between the log₁₀-transformed experimental and generated sequence means. We constructed a null distribution by randomly re-pairing experimental and generated sequence means 10,000 times. As a separate sequence-conditioning control, we retained each DAPI image and regenerated the GFP image with a sequence from a different natural-IDR family. For library-specific controls, we permuted sequences within the natural, composition or patterning library (Figure 5A-B and Supplementary Figure 16).

To measure the fraction of cells with at least one condensate, we applied the CondenSeq detector^8^ to the deposited raw GFP crops. For generated images, we converted normalized GFP values back to intensity units using the dilute-phase mean and standard deviation of the corresponding experimental cell before applying the detector. For each composition variant, we subtracted the condensate-positive cell fraction of its natural parent from that of the variant. We repeated this comparison for the mean condensate pixel fraction. We defined net charge per residue (NCPR) as (nK + nR − nD − nE)/66, where n denotes the count of the indicated amino acid (positively-charged amino-acids: K, lysine, and R, arginine; negatively-charged amino-acids: D, aspartate, and E, glutamate), and aromatic content as the total number of phenylalanine, tyrosine and tryptophan residues. We grouped 1,761 variants of 23 held-out parents by change in NCPR. For changes in aromatic content, we restricted the analysis to variants with |ΔNCPR| ≤ 0.001 (1,146 variants of 22 parents).

We assigned condensate type in the experimental and generated images using the CondenSeq CytoSelf-Support Vector Machine classifier^8,64^. For each sequence, we calculated the nucleolar fraction as the number of cells with a nucleolar condensate divided by the number of cells with any condensate. We assessed the relationship between this fraction and NCPR by Spearman’s correlation, separately for experimental and generated stains (2,729 sequences, Figure 5I).

### Linear Probes for Nuclear Condensate Identity

We obtained sequence-level labels from the medium GFP-expression bin in Supplementary Data 3 of Kappel et al.^8^ We retained sequences with at least 50 scored cells and a condensate-positive cell fraction of at least 0.3. Among condensate-positive cells, we calculated the fraction classified as nucleolar. We assigned a nucleolar label to sequences with a fraction ≥0.5 and a non-nucleolar label to those with a fraction <0.1. We excluded intermediate values. Using the family partition from fine-tuning, this yielded 2,180 training sequences (309 nucleolar) and 725 held-out sequences (56 nucleolar) across 205 families.

We standardized the features and fitted an L2-regularized logistic regression (regularization strength C = 0.05) on the training families. We trained separate probes on four inputs. These were Vermeer’s fine-tuned 1,024-dimensional protein conditioning token, mean-pooled ESM-C 600M embeddings, NCPR alone and a five-feature representation comprising NCPR and the fractions of charged, arginine, lysine and aromatic residues. We evaluated each probe by the area under the receiver operating characteristic curve on held-out sequences (Figure 5J).

## Code and Data Availability

Code is publicly accessible via GitHub at https://github.com/microsoft/vermeer.git. The Human Protein Atlas v23 is used in this study and can be accessed from https://v23.proteinatlas.org/humanproteome/subcellular. Instructions on downloading the full Human Protein Atlas Subcellular dataset, as well as a toy example and tutorial notebook are provided in the GitHub README. Vermeer model weights are publicly accessible from HuggingFace (Vermeer: https://huggingface.co/microsoft/vermeer-L-AP and Vermeer-multi-scale: https://huggingface.co/microsoft/vermeer-L-esm6B-multiscale). Data from Ly et al. (2025) can be downloaded from Mendeley Data at https://doi.org/10.17632/nv9jb8f5mg.1, https://data.mendeley.com/datasets/nv9jb8f5mg/1. CondenSeq (Kappel et al. 2025) data can be downloaded from Bioimage Archive at https://www.ebi.ac.uk/biostudies/bioimages/studies/S-BIAD1738.

## Acknowledgements

We thank Emma Lundberg, Vamsi Mootha, and Kalli Kappel for helpful discussions during the course of this project. We are also grateful to members of the Chen Lab and Microsoft Research New England for their support, feedback, and guidance.

## Declaration of LLM Usage

During the preparation of this work, the authors used Claude Code (Claude Opus 5.0 and 5.5) to assist with model development for Vermeer and data analysis, along with ChatGPT (GPT-6 Astra) and Gemini (Neon) to assist with proofreading and language editing of the manuscript. The authors reviewed and edited all AI-assisted content and take full responsibility for the manuscript.

## Author Contributions

S.K., A.X.L., and F.C. conceptualized the study and designed the experiments. S.K. designed and implemented the Vermeer model and software in consultation with F.C. and A.X.L. D.L., K.K.Y.,

E.Z., and S.S. contributed to data analysis and interpretation. S.K., A.X.L., and F.C. wrote the manuscript with feedback from all other co-authors.

---

**Supplementary Table 1 Candidate unannotated protein localization signals nominated by Vermeer attention profiling and *in silico* deletions.**

